# How Human is an AI Model of the Brain? In Silico Cortical Dynamics Selectively Converge with In Vivo EEG During Naturalistic Viewing

**DOI:** 10.64898/2026.12.23.776403

**Authors:** Robert D. Torrence, Samuel B. Barnett

## Abstract

Machines have long been judged by whether their behavior passes for human; we ask a related question of the brain activity simulated by an artificial intelligence (AI) model. A new class of multimodal foundation models has been trained to predict functional magnetic resonance imaging (fMRI) responses to complex audiovisual stimuli (e.g., movie trailers), which could rapidly advance neuroscience studies if validated across measurement modalities. We tested whether one such model, the second version of Meta’s TRImodal Brain Encoder (TRIBE), simulates stimulus-linked cortical dynamics that converge with independently measured electroencephalography (EEG). Across two independent studies, 40 participants contributed EEG data for 10 movie trailers in Study 1, and 29 different participants contributed EEG data for eight trailers in Study 2. Visual, acoustic, and speech-derived stimulus features were aligned with TRIBE and EEG on 2,152 validated 1-s windows and evaluated using predefined stimulus-neural mappings. The clearest convergence involved visual motion: TRIBE motion-visual activity was negatively associated with occipital beta in 17 of 18 trailers (pooled *r* = −.215) and remained associated with occipital beta after controlling for motion energy (β = −.194; Δ*R*² = .052). Frame-to-frame visual change also tracked early visual TRIBE responses and occipital theta activity, whereas predefined acoustic and speech-related pathways showed mixed, null, or methodologically qualified results. These findings provide evidence of selective cross-modal convergence between in silico cortical dynamics and empirical human EEG that cannot be reduced entirely to measured low-level visual properties. The results do not establish causal mediation, physiological equivalence between fMRI and EEG, or held-out predictive performance. Nonetheless, this work examines human–AI interaction at the neural level and offers one approach to gauging how far AI is from matching, let alone surpassing, the human brain.

## 1 Introduction

We are still fascinated by Dr. Alan Turing’s question “Can machines think?” (Turing, 1950). In this seminal work, “Computing Machinery and Intelligence,” Turing proposed evaluating a machine by whether its behavior could be told apart from a person’s, and more recent work carries that comparison from behavior to brain activity, benchmarking models against neural recordings (Schrimpf et al., 2020) and asking whether a model’s internal responses can be distinguished from those of a brain (Feather et al., 2025). “The hope is that, in not too many years, human brains and computing machines will be coupled together very tightly” (Licklider, 1960). As artificial simulations increasingly converge with actual brain activity, we approach this holy grail of human-machine interaction.

A model trained to predict human activity in silico (d’Ascoli et al., 2026) can be judged by how closely its predictions agree with the brains it models. Conversely, the divergence between what current models predict and what human brains do offers a theoretical gauge of how far AI remains from matching, let alone surpassing (cf., Good, 1965), the human brain. However, empirically determining the extent of that correspondence is challenging in practice, especially because observed variation will be partially due to inherent differences in measurement methodologies (e.g., spatial and temporal precision).

### 1.1 Naturalistic stimuli and TRIBE v2

Naturalistic stimuli provide a demanding test of models of human brain function because they combine continuous sensory change, complex temporal structure, and multiple information streams that unfold simultaneously. Movies have therefore become useful experimental stimuli for investigating how the brain responds under conditions that are richer than conventional event-related paradigms. Functional magnetic resonance imaging (fMRI), electroencephalography (EEG), magnetoencephalography, and intracranial recordings have all demonstrated reliable neural structure during naturalistic viewing, particularly in visual and auditory systems (Chang et al., 2015; Hasson et al., 2004; Isik et al., 2018). Encoding models further show that measurable properties of naturalistic stimuli (e.g., movie clips), including visual motion, can explain substantial variation in visually evoked cortical responses (Nishimoto et al., 2011).

A recent development is the use of large multimodal neural encoding models trained across extensive neuroimaging datasets. The TRImodal Brain Encoder (TRIBE) was introduced as a deep neural network that predicts fMRI responses to video from pretrained text, audio, and video models (d’Ascoli et al., 2025), and its successor (TRIBE v2) is the model examined here. TRIBE v2 integrates representations of video, audio, and language to estimate population-average fMRI responses at high spatial resolution. Model development and evaluation drew on neuroimaging data from 720 individuals, totaling more than 1,000 hours of fMRI, with separate datasets used for training and evaluation (d’Ascoli et al., 2026). Unlike a conventional task-specific encoding model, TRIBE v2 provides time-resolved predicted cortical responses across distributed cortical regions. This creates an opportunity to test whether model-predicted activity captures stimulus-linked neural structure that is also detectable with an independent measurement modality. By estimating stimulus-specific cortical responses for new audiovisual materials, such models can help researchers generate and prioritize hypotheses without acquiring a separate fMRI dataset for every stimulus. These outputs remain model predictions, however, and their usefulness beyond fMRI must be tested against other neural measurement modalities.

### 1.2 EEG as an independent test of model predictions

EEG provides a stringent external comparison because it differs fundamentally from fMRI in both measurement physics and temporal resolution. EEG records electrical potentials at the scalp arising from the summed activity of neuronal populations and provides millisecond-scale temporal resolution (Buzsáki et al., 2012). In contrast, blood oxygen level-dependent (BOLD) fMRI measures hemodynamic changes indirectly associated with neural activity and operates on a substantially slower timescale (Logothetis, 2008). Relationships between oscillatory EEG activity and BOLD responses are therefore expected to vary by frequency, cortical system, and stimulus context rather than exhibit a one-to-one correspondence. Simultaneous EEG-fMRI research has nevertheless demonstrated systematic relationships between visual-cortical BOLD activity and oscillatory power, including inverse associations involving beta-band activity in visual cortex (Scheeringa et al., 2016). Likewise, occipital alpha/low-beta activity carries information about visual motion and can encode the evolving position of moving stimuli (Turner et al., 2023). Cross-modal correspondence between fMRI-derived predictions and EEG should therefore be interpreted as convergence in stimulus-linked neural dynamics rather than physiological equivalence.

These differences make independent EEG data more than an additional outcome measure: they provide a way to examine whether predictions from an fMRI-trained foundation model correspond with neural responses measured using different physiological signals. A model can perform well against fMRI while still capturing relationships specific to BOLD measurements or to the stimulus features used during training. Cross-modal comparisons therefore provide a complementary test of the reach of in silico predictions (although correspondence alone does not establish modality-independent representations or rule out shared stimulus confounding).

Naturalistic audiovisual stimuli also provide a useful framework for testing whether cross-modal convergence is domain-specific. Their visual, acoustic, and linguistic properties vary continuously over time and can be quantified independently of neural responses. Previous research has demonstrated that visual motion and changes in visual content are associated with cortical responses during naturalistic viewing (Isik et al., 2018; Nishimoto et al., 2011). Similarly, neural activity has been shown to track the temporal organization of connected speech, including hierarchical linguistic structures extending beyond basic acoustic properties (Ding et al., 2016). Using movie trailers, Desai et al. (2021) modeled EEG responses to naturalistic audiovisual features, while Desai, Field, and Hamilton (2024) examined how auditory and visual feature encoding differed between audiovisual and unimodal presentation. These findings suggest that different stimulus domains may be reflected in distinct aspects of neural activity. Accordingly, we examined whether visual, acoustic, and speech-derived features were associated with corresponding TRIBE cortical predictions and, where measurable at the scalp, EEG responses. However, convergence was not necessarily expected to be uniform across domains because TRIBE and EEG differ in their measurement targets, spatial and temporal characteristics, and sensitivity to underlying neural processes.

### 1.3 Study aims and hypotheses

The present study therefore examined predefined relationships among movie-trailer features, TRIBE-predicted cortical activity, and empirical EEG responses across two independent studies. Stimulus-to-TRIBE hypotheses included visual motion with motion-sensitive cortex, frame-to-frame visual change with early visual cortex, acoustic intensity with auditory cortex, and speech coverage with inferior frontal language-related cortex. Corresponding stimulus-to-EEG hypotheses tested visual motion with occipital beta power, frame-to-frame visual change with occipital theta power, acoustic intensity with temporal theta power, and speech coverage with temporal theta power. Additional predefined secondary mappings examined other visual, acoustic, and speech-derived features while preserving separate multiplicity-control families rather than using an unrestricted all-by-all search.

Within this broader framework, the visual-motion pathway provided a particularly direct test of cross-modal convergence because the same measurable stimulus property could be related to both a motion-sensitive TRIBE prediction and an independently recorded occipital EEG response. We therefore additionally tested whether TRIBE motion-sensitive visual cortex activity converged with occipital beta across trailers and whether TRIBE explained additional occipital-beta variance after measured visual properties were included. These analyses were intended to determine whether an fMRI-trained foundation model captures reproducible stimulus-linked neural structure that shows correspondence with EEG, while also establishing where convergence is absent, weaker, or methodologically qualified across other predefined stimulus domains. The analyses do not establish causal mediation, neural-source identity, or physiological equivalence between fMRI and EEG. For researchers developing in silico models, such an independent cross-modal test is important because performance against fMRI does not, by itself, establish correspondence with electrophysiological signals. Furthermore, when considering human-AI interaction, this test can suggest how closely an AI model of the brain corresponds in certain respects with measured human neural responses.

## 2 Methods

### 2.1 Overview of the Two EEG Cohorts and Study Design

This investigation used two independent EEG experiments (hereafter Study 1 and Study 2) and combined their recordings with offline TRIBE v2 predictions and time-resolved stimulus features. Study 1 included 40 usable participants (of 43 collected) and 10 trailers. Study 2 included 29 usable participants (of 34 collected) and eight trailers for which both EEG and TRIBE predictions were available. Participants were excluded because of poor EEG recording quality related to excessive movement, malfunctioning electrodes, or high electrode impedances. The studies were approved by the Cedar Pine Marketing Services IRB. Participants were recruited through a recruiting agency (Sago, 2024), provided written informed consent before participation, and received $100 as compensation.

In the present manuscript, Study 1 and Study 2 identify two distinct EEG participant cohorts and their respective sets of movie trailers, not sequential stages of model development or hypothesis generation. Both datasets were evaluated within a common cross-modal analysis framework. We report results separately by study as well as across the complete stimulus set to make it possible to distinguish within-cohort patterns from correspondence observed across both independent collections.

The final cross-modal dataset contained 18 trailers: 10 from Study 1 and eight from Study 2. The trailers advertised films that had not yet been released at the time of the EEG sessions. Inclusion in this cross-modal dataset required usable EEG data and validated TRIBE predictions for the same trailer media. Each trailer was aligned to its verified audiovisual source, yielding 2,152 complete, nonoverlapping 1-s time windows summed across the 18 trailers, each matching stimulus features and TRIBE predictions to group-average EEG. The 2,152 windows therefore index stimulus time, not separate observations for each participant. The participants contributing EEG data were kept constant across all 1-s windows within each trailer. Participants with incomplete exposure were excluded for that trailer only; this affected *Inside Out 2* (38 of 40 participants retained) and *Despicable Me 4* (39 of 40 retained). Participant demographics are summarized in Table 1, and the study design is illustrated in Figure 1.

**Table 1.** Participant Demographic Characteristics by Study.

| **Characteristic** | **Study 1 (*n* = 40)** | **Study 2 (*n* = 29)** |
|---|---|---|
| Age, *M* (*SD*) | 35.88 (5.74) | 36.34 (5.84) |
| Age range | 22–45 | 21–45 |
| **Gender, *n* (%)** |  |  |
| Men | 23 (57.5) | 14 (48.3) |
| Women | 16 (40.0) | 15 (51.7) |
| Other response provided | 1 (2.5) | 0 (0.0) |
| **Race/ethnicity, *n* (%)** |  |  |
| American Indian or Alaskan Native | 0 (0.0) | 0 (0.0) |
| Asian/Pacific Islander | 6 (15.0) | 1 (3.7) |
| Black or African American | 2 (5.0) | 0 (0.0) |
| Hispanic or Latino | 6 (15.0) | 4 (14.8) |
| White/Caucasian | 25 (62.5) | 20 (74.1) |
| Native Hawaiian/Other Pacific Islander | 1 (2.5) | 0 (0.0) |
| Multiple ethnicities/another race | 0 (0.0) | 2 (7.4) |
| No response provided | 0 | 2 |
| **Education, *n* (%)** |  |  |
| Less than high school | 0 (0.0) | 0 (0.0) |
| High school/GED | 0 (0.0) | 1 (3.7) |
| Some college, no degree | 3 (7.5) | 5 (18.5) |
| Associate degree | 6 (15.0) | 5 (18.5) |
| Bachelor’s degree | 19 (47.5) | 12 (44.4) |
| Graduate degree | 9 (22.5) | 4 (14.8) |
| Post-graduate | 3 (7.5) | 0 (0.0) |
| No response provided | 0 | 2 |

*Note.* Values are presented as *n* (%) unless otherwise indicated. Percentages for Study 2 race/ethnicity and education are based on the 27 participants with available data. Demographic characteristics reflect the participants included in the final EEG analytic samples.

**Figure 1.**
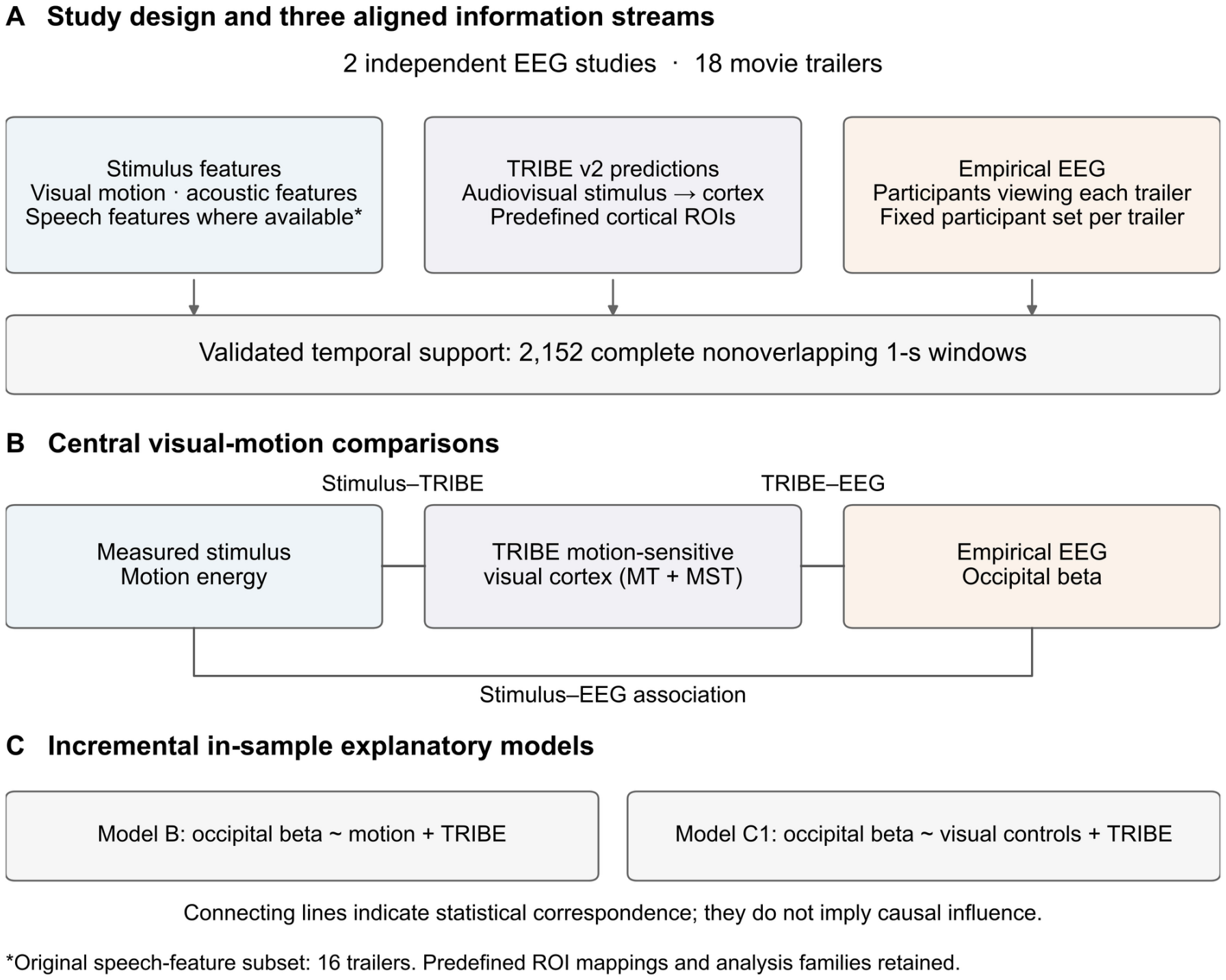
Study design and analytical framework. Three information streams were aligned within each trailer: measured movie-trailer stimulus features, TRIBE v2 predicted cortical responses, and empirical electroencephalography (EEG). (A) Two independent EEG studies contributed 18 trailers (10 in Study 1 and 8 in Study 2), comprising 2,152 complete, nonoverlapping one-second windows. Participant sets were fixed within each trailer. The predefined speech-feature subset contained 16 trailers; its membership was retained. (B) The central visual-motion comparisons related motion energy to the predefined TRIBE motion-sensitive visual region of interest (ROI; MT and MST), motion energy to group-average occipital beta EEG, and the TRIBE ROI to occipital beta. Undirected connecting lines denote statistical correspondence. Data-alignment arrows in A indicate processing flow and do not imply demonstrated causal influences. (C) Incremental models assessed the explanatory contribution of TRIBE beyond motion energy (Model B) and beyond the five predefined visual controls (Model C1). These models quantify in-sample explanatory variance rather than held-out predictive accuracy. Study 1 and Study 2 designate distinct EEG participant cohorts and movie-trailer sets analyzed under the same cross-modal framework; they are not sequential hypothesis-development and validation phases.

### 2.2 Naturalistic Stimuli

Participants viewed commercially released movie trailers under continuous naturalistic viewing conditions. Study 1 had 10 trailers and Study 2 had 8 trailers, from movies that were about to be released in theaters (Table S6). The trailers were obtained from YouTube and downloaded as mp4 files. Stimulus presentation and experimental timing were controlled using PsychoPy (version 2024.1.5; Peirce, et al., 2019). Movie trailers for both studies were presented on a 24-inch monitor with a 60 Hz refresh rate and participants were seated approximately 60 cm from the screen. Before the experiment began, participants were allowed to adjust the audio volume, which was presented via external desktop speakers, to a comfortable listening level, thereby accommodating individual differences in hearing and avoiding presentation levels that were uncomfortably loud or difficult to hear. The selected volume was then maintained during the experimental session.

### 2.3 EEG Acquisition and Preprocessing

EEG was recorded with a 32-channel Brain Products R-Net system (R-Net, Brain Products GmbH, Gilching, Germany) at 5,000 Hz. Data were downsampled to 500 Hz for analysis. The final analysis path used a 0.5-45 Hz band-pass filter; an ICA copy was filtered at 1-45 Hz. Bad channels were identified before common-average rereferencing, ICA was estimated at the data rank (K - 1), artifactual independent components were removed, and previously rejected channels were interpolated after component removal.

Spectral EEG features were summarized in contiguous, nonoverlapping 1-s windows. For each electrode and window, we removed the mean and estimated the one-sided power spectral density with MATLAB’s Welch routine (pwelch), using a single 500-sample periodic Hann taper and a 500-point FFT at 500 Hz (1-Hz bin spacing).Power was quantified in the theta (4-7 Hz), alpha (8-12 Hz), and beta (13-30 Hz) frequency bands and summarized within five predefined scalp regions. We integrated the spectral density over each band using the trapezoidal rule, including both endpoints, converted the resulting band power to decibels (10log_10_), and averaged the dB values across electrodes within each region and then across eligible participants at each trailer-second. The frontal region included Fp1, Fp2, F7, F3, Fz, F4, F8, F9, and F10; the central region included FC5, FC1, FC2, FC6, C3, Cz, and C4; the parietal region included CP5, CP1, CP2, CP6, P9, P7, P3, Pz, P4, P8, and P10; the temporal region included T7 and T8; and the occipital region included O1, Oz, and O2. Regional spectral power was calculated by averaging power across electrodes within each predefined region.

The preprocessing pipeline therefore generated 15 region-frequency features (five scalp regions x three frequency bands). These features were retained as a general EEG feature set, but they were not entered into an unrestricted feature-by-feature search. Inferential stimulus-to-EEG analyses were restricted to 23 predefined stimulus-neural mappings: four mappings in the primary hypothesis family and 19 mappings in the secondary family. These mappings involved seven region-of-interest (ROI)-band outcomes: occipital theta, occipital alpha, occipital beta, temporal theta, temporal beta, parietal theta, and parietal alpha. No stimulus-mapping tests were specified for frontal or central spectral outcomes, temporal alpha, or parietal beta. These excluded region–band combinations were outside the predefined stimulus-mapping hypotheses; their omission should not be interpreted as evidence that they lack physiological relevance or stimulus sensitivity.

### 2.4 TRIBE v2 Predictions and Cortical Regions

TRIBE v2 is a multimodal neural encoding model that combines video, audio, and language representations to predict population-average fMRI responses on the cortical surface (d’Ascoli et al., 2026). Predictions were generated with the released TRIBE v2 model using the study trailer inputs. Each time point contained 20,484 predicted cortical values. Predicted cortical responses were summarized into 11 analysis-specific ROI groups constructed from parcels in the HCP-MMP1 atlas (Glasser et al., 2016). Each ROI time series was calculated as an unweighted mean across its selected bilateral cortical vertices, preserving the frozen HCP-MMP1 parcel-to-vertex assignments. The constituent parcels, original analysis identifiers, and vertex counts for all 11 groups are detailed in Supplementary Table S4.

Eleven cortical ROI groups were retained for the broader analysis framework: early visual cortex, motion-sensitive visual cortex, auditory cortex, temporal association cortex, inferior frontal language-related cortex, dorsal attention network, attention-reorienting network, medial prefrontal valuation regions, orbitofrontal cortex, posterior cingulate cortex/precuneus, and parahippocampal scene-related cortex. Retaining these ROI time series did not imply that every stimulus feature was tested against every ROI. Formal stimulus-to-TRIBE inference was restricted to 16 predefined feature-ROI mappings: four mappings in the primary hypothesis family and 12 mappings in the secondary family. Seven TRIBE ROI groups were represented in those tests: motion-sensitive visual cortex, early visual cortex, auditory cortex, inferior frontal language-related cortex, temporal association cortex, dorsal attention network, and attention-reorienting network. The complete inventory of these 16 predefined features–ROI mappings, including their original primary and secondary hypothesis assignments, is provided in Supplementary Table S5.

TRIBE input events were checked against each trailer’s authoritative audiovisual duration. A provenance audit identified duplication and temporal displacement of word events during expansion of transcripts into audio chunks. The input construction was corrected so that each source word belonged to one audio chunk and its timestamp was transformed to the audiovisual timeline once; incorrect events were not repaired by clipping or shifting predicted time series. Corrected predictions were generated and validated for 11 trailers. The original predictions for five unaffected trailers were retained following input and prediction-provenance checks. The remaining two trailers, *A Quiet Place: Day One* and *Longlegs*, contained no spoken words according to a single-researcher auditory review; their original text-omitted predictions were retained. Non-speech vocalizations remained in the audio inputs. All predictions used the same released TRIBE v2 model and predefined ROI definitions.

### 2.5 Stimulus Feature Extraction

Stimulus features were extracted from the complete validated media files before neural alignment. Video features were calculated at native frame resolution, acoustic features from paired WAV files in short-time windows, and speech timing from paired transcript files where available. The Version 1 registry included motion energy, frame-to-frame visual change, mean luminance, luminance change, visual contrast, visual entropy, cut-related measures, audio RMS, audio spectral flux, speech fraction, and word rate. Native feature products were aggregated to the predefined 1-s neural grid. Visual and acoustic features were complete across all 2,152 analysis windows. The original speech-feature registry contained no word-level timing for *A Quiet Place: Day One* or *Longlegs*; these entries remained missing, and the original 16-trailer speech-feature subset was preserved despite subsequent auditory confirmation that neither trailer contained spoken words.

Motion energy was computed from dense optical flow between adjacent video frames and summarized as the mean flow-vector magnitude. Video frames were converted to normalized grayscale intensity (luma) using Rec. 709 RGB channel weights (0.2126 red, 0.7152 green, and 0.0722 blue). The weighted values were scaled to a 0—1 range without linearizing the original color channels. Visual contrast was calculated as the within-frame standard deviation of grayscale intensity. Luma change was calculated as the absolute difference in mean grayscale intensity between consecutive frames, whereas frame change was calculated as the mean absolute pixel-wise difference in grayscale intensity between consecutive frames. Frame-level measures were averaged within complete, nonoverlapping 1-s windows, with consecutive-frame differences assigned according to the timestamp of the later frame. Hard cuts between shots were identified using a fixed, deterministic scene-change procedure, and the number of detected cuts was counted within each 1-s analysis window. The seven visual features are illustrated schematically in Figure 2. Acoustic RMS and spectral flux were derived from the validated WAV files using fixed short-time parameters. Speech fraction quantified the proportion of each second covered by available speech timing, and word rate quantified word onsets per second.

**Figure 2.**
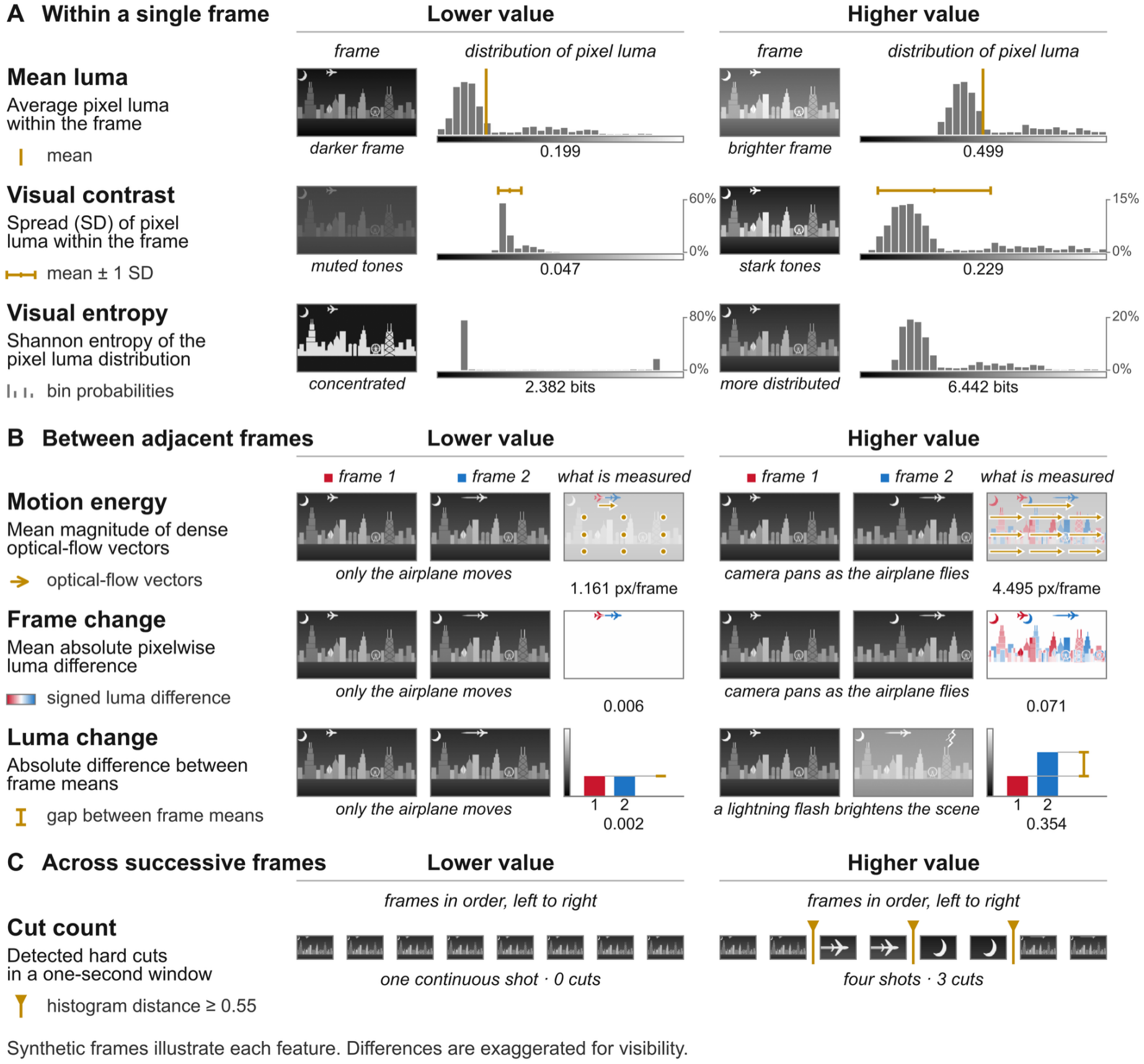
Schematic illustration of the visual stimulus features. Each row compares lower and higher values measured from synthetic frames. **(A)** Single-frame features are mean normalized Rec. 709 luma, its population standard deviation (visual contrast), and Shannon entropy in bits computed from the 256-bin luma histogram. For display, histograms pool probabilities into 32 bins and use a common vertical scale within each row. **(B)** Motion energy is the mean magnitude of dense Farnebäck optical flow between adjacent frames. The arrows show sampled vectors drawn at approximately 2.2 times their displacement on the displayed frame. Dots mark sampled magnitudes below 0.5 pixels per frame. Frame change is the mean absolute pixelwise luma difference. In the signed maps, red marks pixels that darkened and blue marks pixels that brightened. Luma change is the absolute difference between the two frame means. **(C)** Cut count is the number of adjacent-frame transitions within one second whose luma histograms have a total-variation distance of at least 0.55. Eight frames are shown from each 24-frame example. For the trailer analysis, continuous measurements were averaged and detected cuts were summed within complete one-second windows.

The feature registry defined the set of available stimulus descriptors, but feature extraction was distinct from inferential testing. The statistical analysis used predefined stimulus-neural mappings rather than testing every stimulus feature against every TRIBE ROI or EEG ROI-band feature. Continuous predictors were standardized within trailer for the time-resolved models.

### 2.6 Temporal Alignment and Quality Control

Stimulus features, TRIBE predictions, and EEG measures were aligned by the validated audiovisual file for each trailer, with its precise duration and time origin serving as the temporal authority. The inferential grid consisted of complete, nonoverlapping half-open 1-s intervals [k, k + 1), beginning at stimulus time zero. Only windows wholly within the verified audiovisual interval were retained. Any fractional terminal TRIBE prediction window and EEG data outside this support were excluded from the inferential grid; neural series were not warped, interpolated, or stretched to force agreement. Word and derived text events were required to satisfy strict source-time bounds. Small, documented Audio/Video endpoint-metadata rounding differences did not alter word-event timing, model-input support, or the analysis grid.

For each trailer, group-average EEG time series were calculated from a fixed participant set across all retained windows. Participants were included only if valid EEG data were available for the complete audiovisual analysis interval; incomplete participant–trailer observations were excluded for that trailer only rather than truncating the stimulus or varying contributors across time. The final versioned analysis dataset combined 11 regenerated and seven retained TRIBE prediction sources with the unchanged EEG and stimulus measures. All 18 trailers passed input-provenance, timestamp, ROI-mapping, and row-count checks, yielding 2,152 matched complete 1-s windows. The original statistical specifications, study assignments, and participant exclusions were preserved.

### 2.7 Statistical Analysis

Analyses were organized around predefined stimulus-neural mappings rather than an unrestricted all-by-all feature search. Within-trailer associations were calculated as Pearson correlations separately for each trailer and summarized across trailers using Fisher *z* transformation with equal trailer weighting. Study 1 and Study 2 were summarized separately and then pooled. Temporal inference used trailer-preserving circular-shift surrogate procedures to preserve the autocorrelation structure of the time series. Because the aligned seconds were temporally dependent and nested within trailers, the 2,152 rows were not treated as independent experimental replicates.

Here, primary and secondary denote separately defined families of stimulus–neural hypotheses rather than a ranking determined after observing the results. The full inventories and family assignments appear in Supplementary Tables S1 and S2 (and the TRIBE ROI mapping inventory in Supplementary Table S5). For stimulus-to-TRIBE analyses, 16 predefined feature-ROI pathways were evaluated: four in the primary hypothesis family and 12 in the secondary family. Each pathway was tested using both the raw stimulus predictor and a representation convolved with the hemodynamic response function (HRF). To control for the two temporal representations within each pathway, a pathway-level *p*-value was calculated as min[1, 2 x min(*p*_RAW_, *p*_HRF_)]. Benjamini-Hochberg false-discovery-rate (FDR) correction was then applied separately across the four primary pathways and across the 12 secondary pathways. The resulting FDR-adjusted *p*-values are reported as *q*-values. Representation-specific corrected values were also retained to distinguish pathway-level support from support for an individual timing representation.

The four original primary stimulus-to-TRIBE mappings were motion energy to motion-sensitive visual cortex, frame change to early visual cortex, audio RMS to auditory cortex, and speech fraction to inferior frontal language-related cortex. The remaining 12 mappings were predefined secondary analyses. For manuscript presentation, some findings were subsequently categorized as primary, supporting, or exploratory/supplementary according to their relevance to the paper’s central cross-modal question; these presentation categories did not alter the original multiplicity-correction families.

For stimulus-to-EEG analyses, 23 predefined mappings were evaluated using raw, zero-lag stimulus predictors: four in the primary hypothesis family and 19 in the secondary family. Benjamini-Hochberg correction was applied separately across the four primary mappings and the 19 secondary mappings. The four original primary stimulus-to-EEG mappings were motion energy to occipital beta, frame change to occipital theta, audio RMS to temporal theta, and speech fraction to temporal theta. Secondary mappings examined additional predefined visual, acoustic, speech, and word-rate relationships with occipital, temporal, and parietal spectral outcomes. Complete primary and secondary mapping inventories, including nonsignificant results, were retained for supplementary reporting.

The TRIBE-to-EEG analysis quantified raw zero-lag motion-sensitive visual cortex-occipital-beta correlations for each trailer. Directional consistency across the 18 trailers was evaluated using an exact two-sided binomial sign test, with the null hypothesis specifying an equal probability of positive and negative correlations. This test assumes independence of trailer-level correlation signs. Although the two studies included separate participant cohorts, participants viewed multiple trailers within each study, potentially introducing dependence among trailer-level associations. Consequently, the sign-test p-value was interpreted as a supplementary measure of directional consistency rather than independent evidence of participant-level replication. Leave-one-trailer-out summaries were used for the principal visual pathways to evaluate dependence on individual stimuli. A participant-level sensitivity analysis using crossed-bootstrap 95% confidence intervals was also conducted for the primary motion-energy-to-occipital-beta EEG relationship. This analysis examined the consistency of the association across individual participants and trailers, rather than relying on group-average EEG responses.

Incremental models used within-trailer standardized variables. Model A included motion energy as the sole predictor of occipital beta and served as the reference model for Model B, which added TRIBE motion-sensitive visual cortex activity. A broader visual-control model (Model C0) included motion energy, frame change, luminance change, visual contrast, and cut count and served as the reference model for Model C1, which added TRIBE motion-sensitive visual cortex activity to the same predictors. Incremental explanatory value was summarized as the change in in-sample R-squared between each reference model and its TRIBE-augmented counterpart. Inference for the TRIBE coefficient used the validated conditional temporal-surrogate procedure, and the two predefined incremental TRIBE tests were controlled with Holm correction. The broader visual-control model was retained despite high collinearity among visual predictors because it remained identifiable; the maximum visual-predictor variance inflation factor was 28.41, whereas the maximum TRIBE variance inflation factor was 1.90.

The primary cross-stimulus evidence therefore rested on within-trailer effects, equal-trailer summaries, temporal-surrogate inference, multiplicity correction within predefined hypothesis families, study-specific direction, and stimulus-level robustness. These analyses quantify statistical association and in-sample explanatory value; they do not establish causal mediation, physiological equivalence between EEG and fMRI, or held-out predictive performance.

### 2.8 Exploratory Between-Trailer Visual-Motion Analysis

To examine whether visual-motion characteristics differed systematically across stimuli in ways related to neural variability, we conducted a separate exploratory analysis using the validated corrected TRIBE predictions and unchanged EEG and stimulus data. Each of the 18 trailers (10 in Study 1 and 8 in Study 2) contributed one between-trailer observation; the 2,152 aligned 1-s windows were used only to calculate within-trailer summaries, not treated as independent observations for these tests. Using unstandardized one-second values, we calculated the mean and sample standard deviation (*SD*) of dense optical-flow motion energy (pixels/frame), the *SD* of predicted motion-sensitive visual cortex activity (bilateral MT/MST; normalized TRIBE model units), and the *SD* of group-average occipital beta power (dB). The existing signed zero-lag TRIBE–occipital beta correlation for each trailer was transformed to negative Fisher *z* (i.e., −atanh(*r*)) such that larger values indicated stronger negative correspondence. The three primary exploratory comparisons related motion-energy *SD* to TRIBE *SD*, occipital beta *SD*, and negative correspondence strength. Two separately defined secondary comparisons related mean motion energy to mean TRIBE output and mean occipital beta, respectively.

Associations across trailers were summarized with unadjusted Pearson correlations and Spearman rank correlations. Paired study-stratified resampling (20,000 trailer-bootstrap draws, preserving the 10 & 8 trailer study composition) provided percentile 95% confidence intervals for unadjusted Pearson correlations. For inferential tests, both variables were residualized on study membership, and residual outcomes were permuted within study (49,999 draws) using a two-sided absolute-correlation statistic. Benjamini–Hochberg adjustment was applied separately to the three primary exploratory tests and the two secondary mean-level tests. Thus, the marginal Pearson estimates and bootstrap intervals describe unadjusted associations, whereas the reported permutation *p* and FDR *q* values evaluate study-adjusted associations. Study-specific, leave-one-trailer-out, duration, and EEG participant-count sensitivities were descriptive checks. These analyses were not part of the original predefined hypothesis families or a preregistered design; no additional ROI, frequency band, or timing-lag search was conducted.

## 3 Results

### 3.1 Overview of Predefined Analyses

Study 1 and Study 2 refer to the two independent EEG experiments described in the Method section, with separate participant cohorts and 10 and eight trailers, respectively. Analyses were conducted within trailers, summarized separately by study, and then combined using equal trailer weighting. The frozen analysis framework comprised predefined stimulus-neural mappings rather than an unrestricted all-by-all search. Stimulus-to-TRIBE analyses included four primary and 12 secondary feature-ROI mappings, each evaluated using raw and HRF-convolved stimulus predictors. Stimulus-to-EEG analyses included four primary and 19 secondary mappings evaluated at raw zero lag. The primary hypothesis families therefore included visual, acoustic, and speech-related pathways in both domains. The primary visual-pathway results are summarized in Table 2. Complete stimulus-to-TRIBE and stimulus-to-EEG statistical results, including nonsignificant pathways, are reported in Supplementary Tables S1 and S2, respectively.

**Table 2.** Key Visual-Pathway Results.

| **Analysis** | **Study 1** | **Study 2** | **Pooled** | **Direction** | **Inference** |
|---|---|---|---|---|---|
| Motion energy -> TRIBE motion-sensitive visual cortex | *r* = .352 | *r* = .307 | *r* = .333 | 18/18 positive | *p* < .001; *q* < .001 |
| Motion energy -> occipital beta | *r* = -.148 | *r* = -.097 | *r* = -.125 | 16/18 negative | *p* < .001; *q* < .001 |
| TRIBE motion-sensitive visual cortex -> occipital beta | *r* = −.256 | *r* = −.163 | *r* = −.215 | 17/18 negative | *p* < .001 |
| Model B TRIBE coefficient | β = −.230 | β = −.149 | β = −.194 | Both studies negative | *p* < .001; Holm *p* < .001 |
| Model C1 TRIBE coefficient | β = −.205 | β = −.134 | β = −.174 | Both studies negative | *p* < .001; Holm *p* < .001 |

*Note.* Correlation effects are back-transformed equal-trailer Fisher means; incremental coefficients are equal-trailer means of within-trailer standardized regression coefficients. The exact two-sided binomial sign test for the TRIBE–occipital beta association yielded *p* < .001 (17 of 18 negative correlations). This *p*-value assumes independent trailer-level signs and should be interpreted cautiously because participants contributed EEG data to multiple trailers within each study. The sign test is distinct from the temporal-surrogate and multiplicity-adjusted tests.

### 3.2 Cross-Study TRIBE-EEG Convergence

Across the validated temporal grid, TRIBE motion-sensitive visual cortex activity was negatively associated with occipital beta in 17 of 18 trailers (Figure 3). The corrected equal-trailer Fisher-z mean corresponded to *r* = −.256 in Study 1, *r* = −.163 in Study 2, and *r* = −.215 across both studies. Nine of 10 Study 1 trailers and all 8 Study 2 trailers showed negative correlations. The exact two-sided trailer-level sign test remained *p* < .001. Corrected leave-one-trailer-out pooled effects remained negative, ranging from *r* = −.231 to −.199. Seven of 18 trailer-level temporal-surrogate tests showed nominal support; directionally consistent associations should not be interpreted as individually significant in all trailers. Representative cortical predictions and corresponding EEG time series are shown in Figure 4; inference used all 18 trailers.

**Figure 3.**
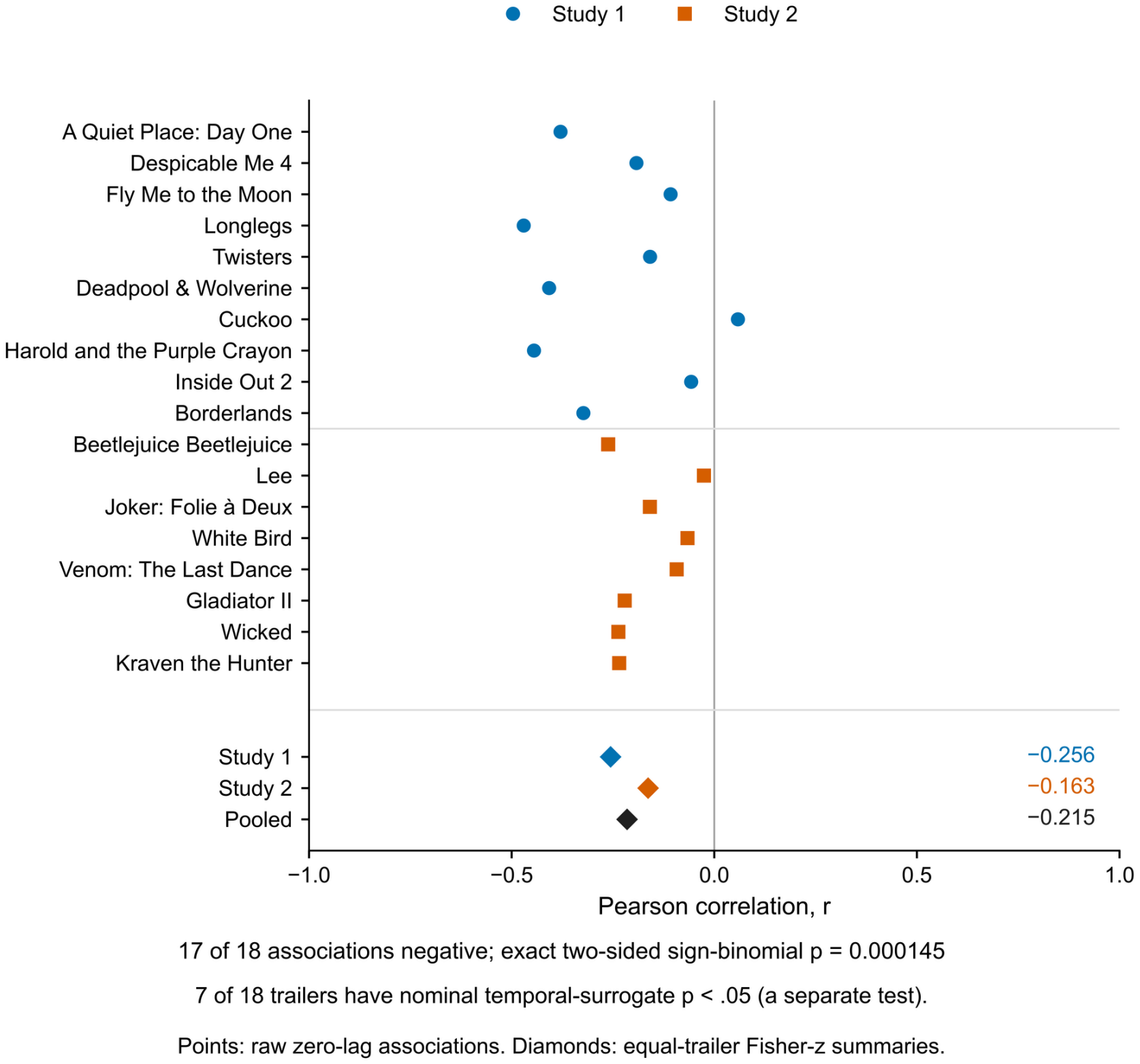
Cross-modal correspondence between predicted visual activity and occipital beta. Points show each trailer’s raw, zero-lag Pearson association between TRIBE motion-sensitive visual ROI activity and group-average occipital beta EEG. Blue circles denote Study 1 and vermillion squares Study 2; the original trailer order is retained. Diamonds show equal-trailer Fisher-z summaries: Study 1, r = −0.256; Study 2, r = −0.163; pooled, r = −0.215. The vertical line marks zero. Negative associations occurred in 17 of 18 trailers (exact two-sided sign-binomial p = 0.000145). This directional-consistency test treats trailer signs as the units and is distinct from the per-trailer temporal-surrogate procedure. Only 7 of 18 trailers had nominal temporal-surrogate p < .05; the 17 negative associations should not be interpreted as 17 individually supported effects. All correlations use unsmoothed one-second observations. ROI, region of interest; EEG, electroencephalography.

**Figure 4.**
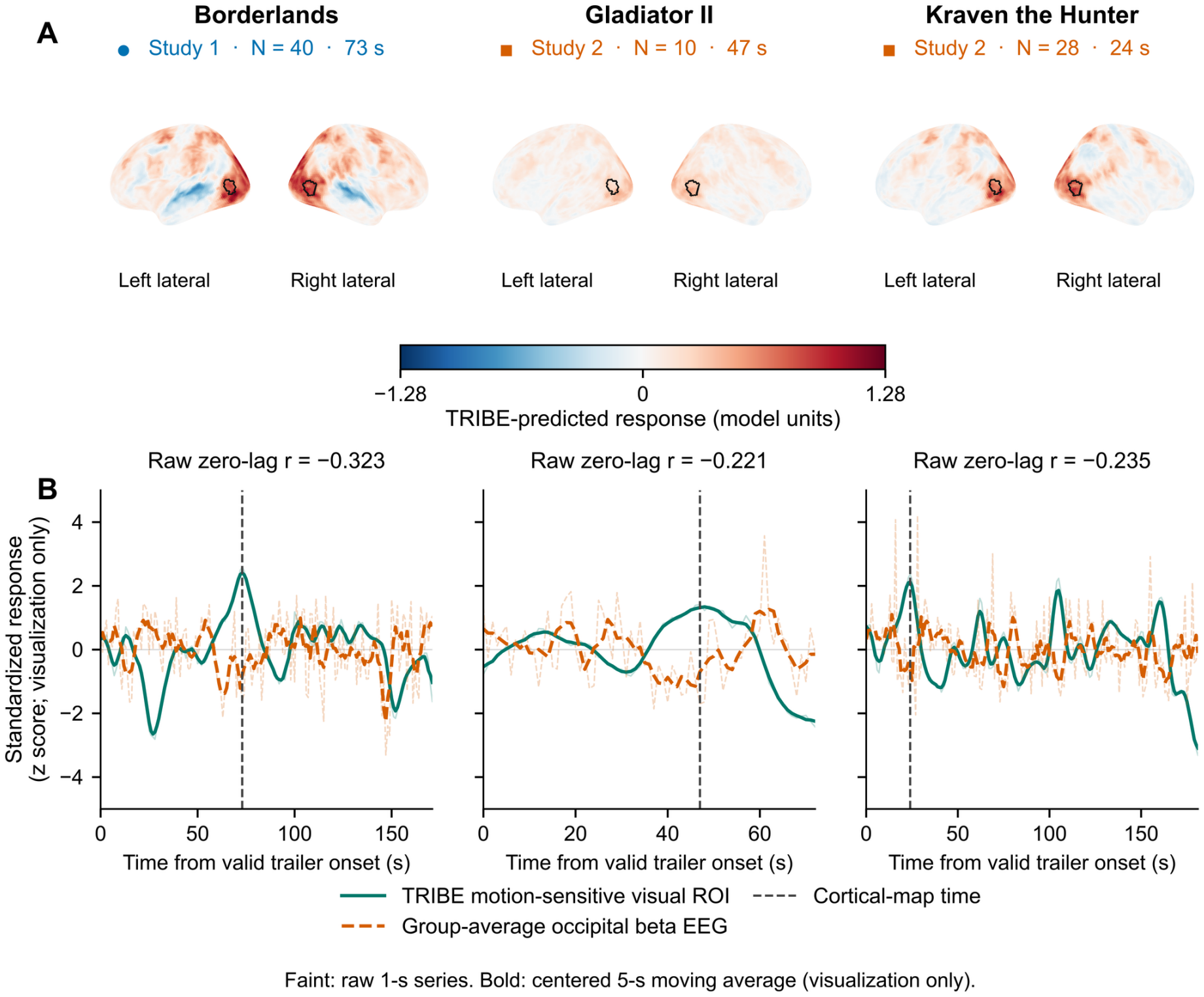
Predicted cortical responses and corresponding EEG dynamics. (A) TRIBE-predicted responses for the three previously selected illustrative trailers: *Borderlands* (Study 1, 73 s; N = 40), *Gladiator II* (Study 2, 47 s; N = 10), and *Kraven the Hunter* (Study 2, 24 s; N = 28). N denotes the fixed complete-exposure EEG participant count. Left and right lateral inflated cortical surfaces use the original fsaverage5 vertex mapping and a common diverging scale (±1.275203 model units); black contours mark the predefined motion-sensitive visual ROI. The original examples and snapshot times were held fixed. (B) Within-trailer standardized TRIBE ROI responses (solid teal) and group-average occipital beta EEG (dashed vermillion). Faint lines show the original one-second observations; bold lines show centered five-second moving averages for visualization only. At the boundaries, averages use the available observations without padding. Standardization uses the within-trailer sample standard deviation; smoothed traces are not rescaled. Vertical dashed lines mark the cortical-map times. Raw, zero-lag Pearson correlations, calculated from the unsmoothed observations, are −0.323, −0.221, and −0.235, respectively. These examples are descriptive; statistical inference uses all 18 trailers. Neither shared timing nor visual similarity establishes physiological equivalence or a causal relationship.

### 3.3 Primary Stimulus-to-TRIBE Analyses

Motion energy was positively associated with TRIBE motion-sensitive visual cortex activity (Figure 5), with corrected *r* = .352 in Study 1, *r* = .307 in Study 2, and pooled *r* = .333. Temporal-surrogate inference yielded *p* < .001, and the pathway survived correction across the four primary TRIBE hypotheses (*q* < .001). Corrected leave-one-trailer-out pooled effects ranged from *r* = .317 to .347.

**Figure 5.**
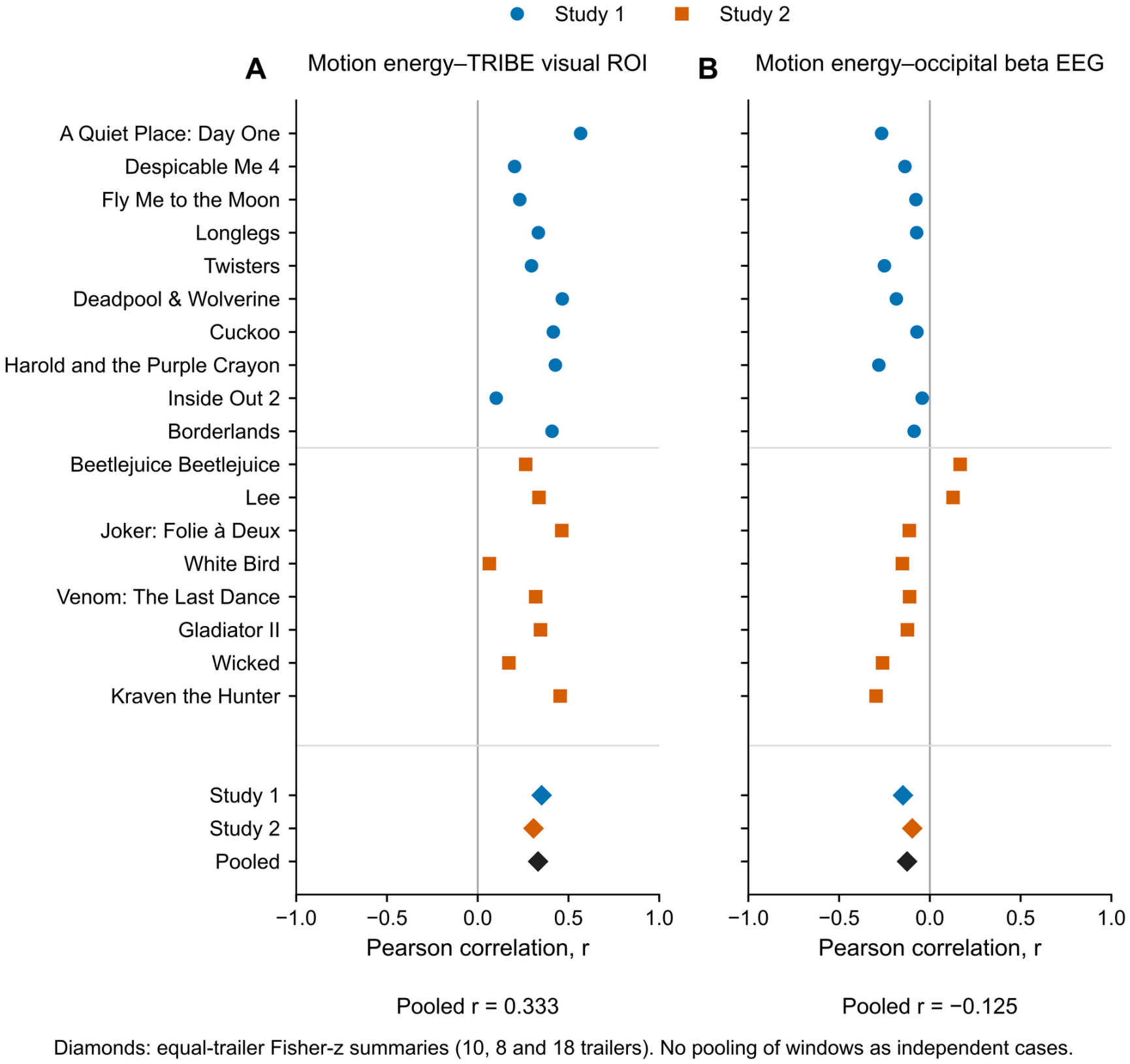
Physical visual motion and neural responses. Trailer-level Pearson correlations between motion energy and (A) TRIBE motion-sensitive visual activity and (B) group-average occipital beta EEG. Blue circles indicate the 10 Study 1 trailers and vermillion squares the 8 Study 2 trailers, in the original study grouping and trailer order. Diamonds show Study 1, Study 2, and pooled summaries, with a black diamond for the pooled result. Each summary is the inverse Fisher transformation of the equally weighted mean of trailer-level Fisher-z correlations; time windows were not pooled as independent observations. The pooled associations are r = 0.333 for motion energy–TRIBE and r = −0.125 for motion energy–EEG. Both panels use the full correlation range and a vertical zero-reference line. The distinct magnitudes and directions describe separate associations; the stronger stimulus–TRIBE relationship does not establish a correspondingly strong stimulus–EEG relationship. ROI, region of interest; EEG, electroencephalography.

Frame-to-frame visual change was positively associated with TRIBE early visual cortex activity, with corrected pooled *r* = .433. Temporal-surrogate inference yielded *p* < .001, and the pathway survived primary-family correction (*q* < .001). These results support stimulus-linked early-visual model responses, without establishing equivalent EEG and fMRI physiology.

In contrast, the primary acoustic RMS-to-auditory cortex pathway was not supported. The corrected raw association was small and negative (pooled *r* = −.026), with nonsignificant temporal-surrogate inference (*p* = .639) and pathway *q* = .218. The HRF-convolved representation was also unsupported (pooled *r* = −.105, *p* = .109; pathway *q* = .218).

Speech fraction was positively associated with TRIBE inferior frontal language-related cortex activity across the original 16 trailers with speech-feature timing (corrected pooled raw *r* = .340, *p* < .001; pathway *q* < .001). The HRF-convolved result was also positive (pooled *r* = .285, *p* = .001). The transcript-construction error affecting model inputs was corrected before these analyses; the two trailers without spoken words remained outside the frozen speech-feature subset. These TRIBE associations demonstrate alignment with transcript-derived features but do not constitute independent EEG validation of language-related cortical predictions.

### 3.4 Primary Stimulus-to-EEG Analyses

Motion energy was negatively associated with occipital beta (Figure 5), with *r* = - .148 in Study 1, *r* = -.097 in Study 2, and pooled *r* = -.125. Sixteen of 18 trailer-level correlations were negative. Temporal-surrogate inference yielded *p* < .001, and the association survived correction across the four primary EEG pathways, *q* < .001. Leave-one-trailer-out pooled effects ranged from *r* = -.142 to -.115.

Frame change was positively associated with occipital theta, with *r* = .107 in Study 1, *r* = .135 in Study 2, and pooled *r* = .120. Thirteen of 18 trailers showed positive correlations. Temporal-surrogate inference yielded *p* < .001, with *q* = .00020 after correction, and leave-one-trailer-out pooled effects ranged from *r* = .107 to .136.

The primary acoustic RMS-to-temporal-theta pathway did not survive correction. Audio RMS was negatively associated with temporal theta in Study 1 (*r* = -.111) but showed little association in Study 2 (*r* = -.014), yielding pooled *r* = -.068. The pooled temporal-surrogate test was nominally significant, *p* = .0413, but the effect did not survive correction across the four primary EEG pathways, *q* = .055.

The primary speech-fraction-to-temporal-theta pathway was unsupported. Across the 16 speech-eligible trailers, Study 1 showed *r* = .072 and Study 2 showed *r* = -.021, with pooled *r* = .025, *p* = .489, *q* = .489. The opposing study-level directions further indicate that this pathway was not reproducible across the two trailer sets.

### 3.5 Participant-Level Sensitivity for the Motion-to-Beta Relationship

A participant-level sensitivity analysis provided a complementary assessment of the primary motion-energy-to-occipital-beta relationship, examining associations across individual participant–trailer observations rather than relying on group-average EEG responses. The participant-level association was negative in Study 1 (*r* = −.056, crossed-bootstrap 95% CI [−.086, −.029]), Study 2 (*r* = −.036, 95% CI [−.085, .013]), and pooled across both studies (*r* = −.047, 95% CI [−.074, −.019]). In Study 2, the participant-level confidence interval included zero, despite a nominally significant group-average temporal-surrogate test (*r* = −.097, *p* = .033). These procedures address different questions: the temporal-surrogate test evaluates stimulus-linked associations in group-average EEG activity, whereas the crossed-bootstrap analysis assesses the stability of the association across participants and trailers. Thus, although the overall participant-level association was negative, the Study 2 findings provide less conclusive evidence that the relationship is consistently observed across individual participants.

### 3.6 Integrated Visual-Motion Pathway

The visual-motion findings formed the clearest directionally coherent pathway across stimulus features, model-predicted cortical responses, and empirical EEG, and it was the most reproducible of the predefined pathways across both studies and modalities. Greater physical motion was associated with stronger TRIBE motion-sensitive visual cortex activity and lower occipital beta, while stronger TRIBE motion-sensitive visual cortex activity was itself associated with lower occipital beta (Figures 4 and 5). Because each component was estimated independently, the pattern provides convergent evidence for a shared stimulus-linked relationship but does not establish mediation or causal direction.

### 3.7 TRIBE Explained Additional Occipital-Beta Variance Beyond Visual Motion

The incremental models tested whether the TRIBE–EEG relationship could be explained entirely by measured visual properties (Figure 6; Table 3). In Model B, which included motion energy and TRIBE motion-sensitive visual cortex activity, the corrected pooled standardized TRIBE coefficient was β = −.194, 95% CI [−.273, −.114], with Study 1 β = −.230 and Study 2 β = −.149. Adding TRIBE increased in-sample explanatory variance by Δ*R*² = .052. Conditional temporal-surrogate inference yielded *p* < .001, with Holm-adjusted *p* < .001 across the two predefined incremental tests. Corrected leave-one-trailer-out pooled coefficients remained negative, ranging from β = −.211 to −.176.

**Figure 6.**
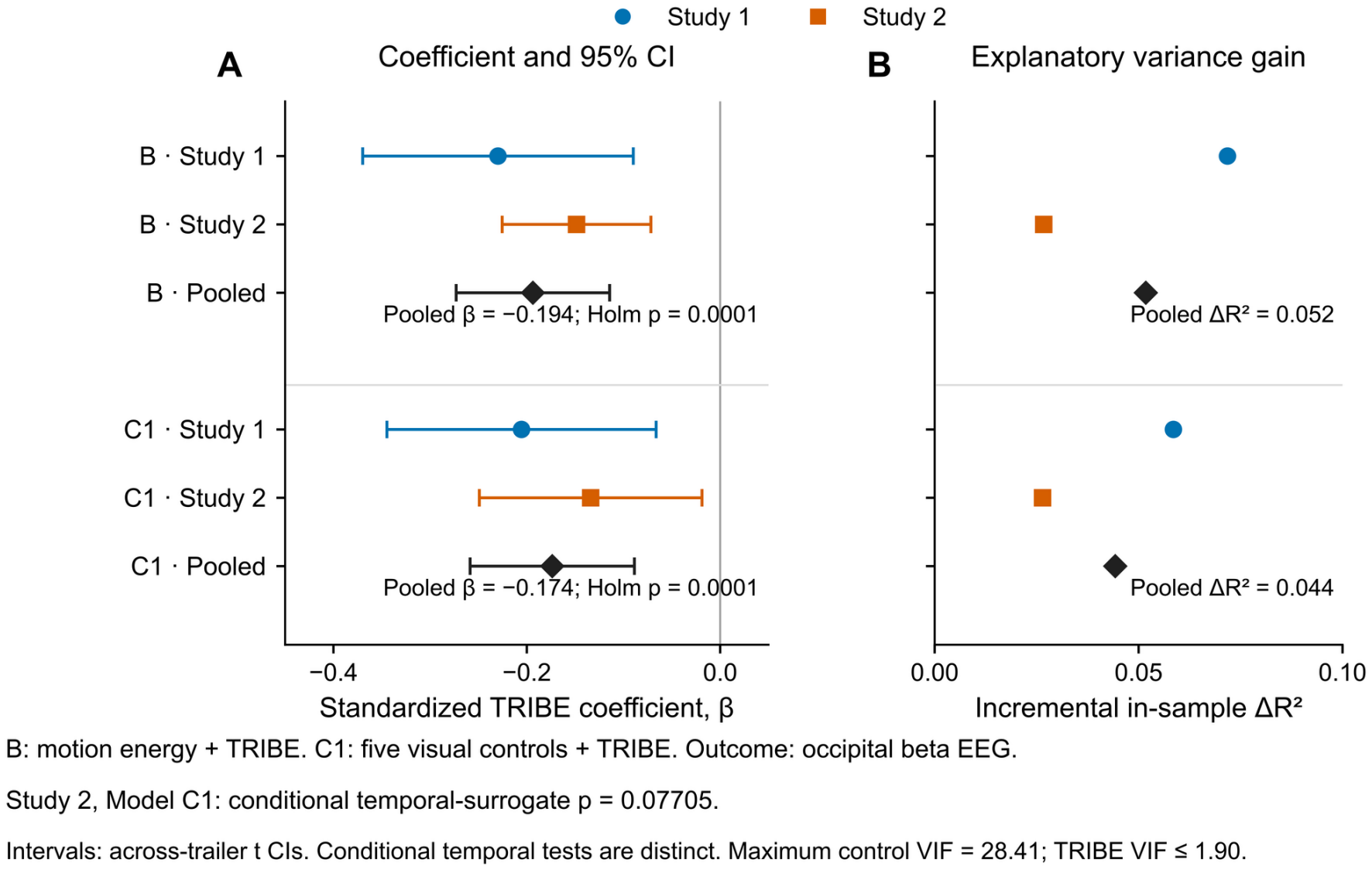
Incremental explanatory contribution of TRIBE. (A) Mean standardized TRIBE coefficients and 95% confidence intervals (CIs) for Model B (occipital beta EEG regressed on motion energy and TRIBE motion-sensitive visual activity) and Model C1 (motion energy, frame change, luminance change, visual contrast, cut count, and TRIBE). Coefficients were estimated within trailers using the predefined standardization and combined with equal trailer weights. Blue circles, vermillion squares, and black diamonds denote Study 1, Study 2, and pooled estimates, respectively. CIs are Student-t intervals across independent trailer coefficients (10, 8, and 18 trailers), not intervals treating seconds as independent replicates. (B) Mean incremental in-sample R² relative to the corresponding stimulus-only model; no gain confidence intervals are implied. Pooled results are Model B: β = −0.194, 95% CI [−0.273, −0.114], ΔR² = 0.052; Model C1: β = −0.174, 95% CI [−0.259, −0.089], ΔR² = 0.044. Both pooled conditional temporal-surrogate tests have Holm-adjusted p = 0.0001 across the two predefined incremental tests. The original conditional null residualizes TRIBE against nuisance predictors, circularly shifts the residual, reprojects it against the same nuisance predictors, and refits with fixed EEG and stimulus observations (19,999 joint surrogate draws). These p values address a different uncertainty procedure from the across-trailer CIs. Study 2 Model C1 remains nonsignificant under the conditional temporal test (p = 0.07705), despite its CI excluding zero. Existing visual-control collinearity is retained (maximum variance inflation factor [VIF] = 28.41; TRIBE VIF ≤ 1.90). ΔR² denotes incremental in-sample explanatory variance, not held-out performance. EEG, electroencephalography.

**Table 3.**
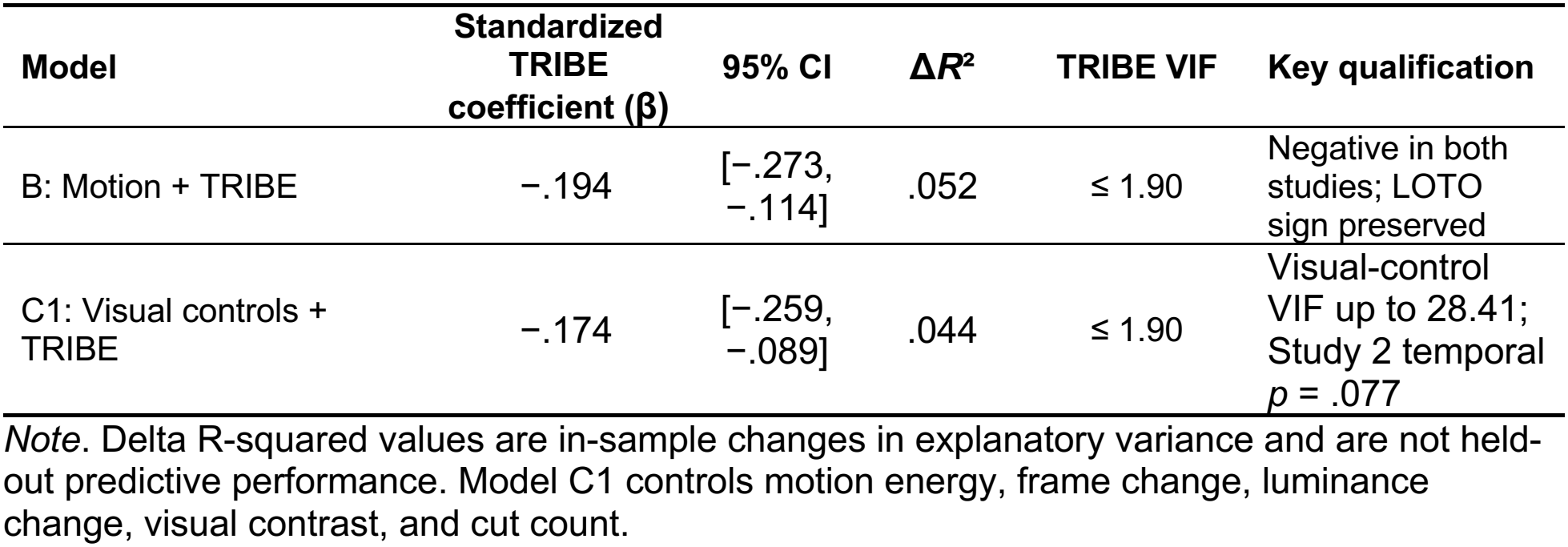
Incremental TRIBE Models Predicting Occipital Beta.

The broader visual-control model produced the same general pattern. After controlling for motion energy, frame change, luminance change, visual contrast, and cut count, corrected TRIBE motion-sensitive visual cortex activity remained negatively associated with occipital beta (pooled β = −.174, 95% CI [−.259, −.089]), with β = −.205 in Study 1 and β = −.134 in Study 2. Adding TRIBE increased in-sample explanatory variance by Δ*R*² = .044. The pooled conditional temporal-surrogate test yielded *p* < .001, with Holm-adjusted *p* < .001. The Study 2 conditional temporal-surrogate test remained nonsignificant (*p* = .077), so the pooled finding should not be presented as independently significant in both studies. Collinearity among the visual-control predictors remained high (maximum VIF = 28.41), whereas the TRIBE term itself had low collinearity (maximum VIF = 1.90).

### 3.8 Secondary and Exploratory Stimulus-to-TRIBE Findings

Beyond the four primary TRIBE mappings, 10 of 12 predefined secondary pathways survived pathway-level FDR correction (Supplementary Table S1). These included associations of mean luminance, luminance change, and visual contrast with early visual cortex activity; visual entropy with attention-reorienting activity; cut count with dorsal attention activity; and frame change with motion-sensitive visual cortex activity. Audio spectral flux was negatively associated with TRIBE auditory cortex activity (corrected pooled raw *r* = −.155, pathway *q* = .031). Speech- and word-derived mappings with inferior frontal language-related and temporal association cortex activity also survived correction, but these model-feature associations should not be interpreted as independent cross-modal EEG validation.

Two predefined secondary TRIBE pathways did not survive pathway-level FDR correction: visual entropy to dorsal attention (*q* = .143) and cut count to attention reorienting (*q* = .076). The latter had passed correction in the original, pre-repair analysis but no longer met the adjusted threshold after regeneration of validated model inputs. Moreover, the raw and HRF timing representations were not uniformly supported even among pathways with a significant combined pathway test. The complete corrected raw and HRF results, including nonsignificant mappings, are reported in Supplementary Table S1.

### 3.9 Secondary and Exploratory Stimulus-to-EEG Findings

Seven of the 19 predefined secondary stimulus-to-EEG mappings survived their separate FDR correction (Supplementary Table S2). Motion energy was positively associated with occipital theta (pooled *r* = .140, *q* < .001), whereas frame change was negatively associated with occipital beta (pooled *r* = -.107, *q* < .001). Visual contrast was negatively associated with occipital beta (pooled *r* = -.111, *q* < .001), and visual entropy was negatively associated with parietal alpha (pooled *r* = -.141, *q* < .001).

Acoustic spectral features also produced several secondary EEG associations. Audio flux was negatively associated with temporal theta (pooled *r* = -.123, *q* = .004) and temporal beta (pooled *r* = -.169, *q* = .002), while audio RMS was negatively associated with temporal beta (pooled *r* = -.113, *q* = .008). By contrast, several other predefined mappings did not survive correction, including motion energy to occipital alpha, frame change to occipital alpha, luminance-based mappings, cut-count mappings, and all four speech- or word-rate-to-temporal EEG mappings. Complete significant and nonsignificant results are reported in Supplementary Table S2.

### 3.10 Exploratory Between-Trailer Motion Variability

Across 18 trailers, motion-energy *SD* was not reliably associated with the *SD* of TRIBE motion-sensitive visual predictions (*r* = −.112, 95% study-stratified trailer-bootstrap CI [−.462, .268]; study-adjusted permutation *p* = .653), the *SD* of group-average occipital beta (*r* = .069, 95% CI [−.315, .408]; *p* = .742), or the strength of negative TRIBE–beta correspondence (*r* = .107, 95% CI [−.497, .667]; *p* = .582). All three study-adjusted tests had FDR *q* = .742 (Supplementary Table S3; Supplementary Figures E1 and E2). The broad intervals, especially for correspondence strength, leave substantial uncertainty; the results neither establish negligible associations nor demonstrate invariance across motion conditions.

In secondary exploratory analyses, trailers with greater mean motion energy also showed higher mean TRIBE motion-sensitive visual model output (*r* = .610, 95% CI [.298, .928]; Spearman ρ = .680; study-adjusted *r* = .575, *p* = .017, *q* = .034). Because TRIBE predictions are expressed in a learned normalized model-output scale rather than calibrated absolute BOLD units, this finding does not establish greater absolute physiological cortical activation. Mean motion was not supported as a correlate of mean occipital beta power (*r* = −.125, 95% CI [−.550, .336]; study-adjusted *p* = .673, *q* = .673). Descriptive comparisons of all 18 trailers are provided in Supplementary Figure E3. Differences in group-average beta variability also require caution because participant numbers and signal averaging varied across trailers.

### 3.11 Summary of the Broader Result Pattern

The broader predefined analysis set did not show uniform convergence across stimulus modalities or neural outcomes. Visual pathways produced the most consistent associations, including the primary motion and frame-change results and several secondary occipital EEG relationships. Acoustic RMS did not support the original auditory TRIBE hypothesis and did not survive correction for the primary temporal-theta EEG hypothesis, although several secondary acoustic EEG associations and the audio-flux-to-TRIBE auditory pathway were supported. Transcript-derived features were associated with language-related TRIBE predictions, but speech- and word-rate EEG mappings were unsupported. Taken together, the findings support selective stimulus-linked statistical correspondence rather than general agreement across all predefined pathways.

## 4 Discussion

The present study tested whether cortical dynamics predicted by an fMRI-trained multimodal foundation model show reproducible statistical correspondence with independently recorded human EEG during naturalistic movie viewing. Across the predefined visual, acoustic, and speech-related pathways, convergence was selective rather than uniform. The most consistent effects occurred within visual pathways. Motion energy tracked TRIBE motion-sensitive visual cortex activity in all 18 trailers and was negatively associated with occipital beta, while TRIBE motion-sensitive visual cortex activity was itself negatively associated with occipital beta in 17 of 18 trailers. Frame-to-frame visual change also tracked early visual cortex TRIBE activity and occipital theta. In contrast, the primary acoustic RMS pathways were unsupported after multiplicity correction, and speech-related EEG mappings were largely null. The overall pattern therefore supports a limited form of cross-modal convergence in which some model-derived cortical dynamics correspond with stimulus-linked EEG variation, but this correspondence does not generalize uniformly across stimulus domains or neural measures.

### 4.1 Visual motion and TRIBE–EEG correspondence

The visual-motion pathway provides the clearest empirical example of selective correspondence in the present study. Previous fMRI encoding research has demonstrated that spatiotemporal representations of visual motion can account for cortical responses to natural movies (Nishimoto et al., 2011), while intracranial electrophysiological recordings have shown that changes in visual information can be decoded during movie viewing (Isik et al., 2018). Although these findings provide a foundation for the present investigation, the dense optical-flow measure used here differs from the spatiotemporal motion-energy filters employed by Nishimoto et al. (2011). In the present data, greater visual motion was associated with stronger TRIBE motion-sensitive visual cortex activity across all 18 trailers and lower occipital beta power in 16 of 18 trailers. Previous research has also demonstrated that occipital alpha/low-beta oscillations contain information about the position of moving stimuli (Turner et al., 2023). However, that finding does not establish that increased visual motion produces reductions in beta-band power. The present results therefore suggest that both model-predicted cortical activity and empirical EEG are sensitive to dynamic visual properties, without establishing a shared physiological mechanism or direct equivalence between the two measures.

TRIBE motion-sensitive visual cortex activity was also negatively associated with occipital beta across nearly all trailers. In a simultaneous EEG–fMRI study employing a visual-attention paradigm, Scheeringa et al. (2016) reported negative associations between beta-band power and BOLD responses in deep layers of early visual cortex. Although this provides a precedent for inverse electrophysiological–hemodynamic relationships, it does not establish that the present TRIBE predictions and scalp EEG signals reflect the same neural populations or physiological processes. The observed relationship is therefore best understood as co-fluctuation in stimulus-linked population dynamics rather than evidence that the model and EEG measure the same neural source, that scalp beta originates from the modeled cortical population, or that one signal causally mediates the other.

The magnitude of the observed effects also warrants a conservative interpretation. The pooled association between TRIBE motion-sensitive visual cortex activity and occipital beta was modest (*r* = −.215), and the motion-energy-to-occipital-beta relationship was smaller still (pooled *r* = -.125). The value of these effects lies less in their absolute magnitude than in their directional consistency across two independent studies and their survival under autocorrelation-aware inference. These findings therefore provide evidence of reproducible statistical correspondence, but not of strong or comprehensive correspondence between in silico cortical predictions and electrophysiological activity. Although the negative TRIBE–occipital beta association was observed in 17 of 18 trailers, the exact binomial sign test assumes independence of trailer-level signs. Because participants viewed multiple trailers within each study, this assumption may not be fully satisfied, potentially affecting the calibration of the associated p-value. Nevertheless, the observed directional pattern was consistent across both independent study cohorts, with negative correlations in 9 of 10 Study 1 trailers and all 8 Study 2 trailers.

The group-average nature of the principal EEG analyses further constrains interpretation. Averaging across participants emphasizes neural activity that is consistently time-locked to the stimulus while reducing idiosyncratic inter-individual variability. The resulting temporal associations therefore quantify shared population-level stimulus tracking rather than uniform coupling within individual participants. This emphasis on shared responses suits the comparison being made: TRIBE v2 predicts a population-average response, and neural similarity across viewers of movie trailers has itself been used as a measure of collective engagement that predicts later recall and ticket sales (Barnett & Cerf, 2017). Both sides of the comparison therefore describe an audience rather than an individual, and whatever distinguishes one viewer from another lies outside the predictions used here. This distinction is evident in the participant-level sensitivity analysis for the motion-energy-to-occipital-beta relationship. Participant-level effects were negative in both studies and pooled across studies, but they were smaller than the group-average temporal effect, and the Study 2 crossed-bootstrap confidence interval included zero. The two analyses address different questions: the group-average analysis examines how visual motion relates to EEG activity averaged across participants, emphasizing responses consistently associated with the stimulus, whereas the participant-level analysis examines how reliably this relationship is observed across individual participants and trailers. Accordingly, the stronger group-average result should not be interpreted as evidence that comparable motion-beta coupling occurs reliably within each participant.

### 4.2 Incremental association beyond measured visual features

The incremental models provide additional evidence that the TRIBE-EEG relationship was not reducible entirely to the measured visual descriptors, but they should also be interpreted cautiously. When motion energy was entered alongside TRIBE motion-sensitive visual cortex activity, the TRIBE term accounted for approximately 5.2% additional in-sample variance in occipital beta. After frame change, luminance change, visual contrast, and cut count were included, the incremental contribution was approximately 4.4%. These quantities describe explanatory improvement within the fitted data and do not represent held-out predictive performance. The analyses therefore support incremental statistical association rather than generalizable prediction. In addition, the broader visual-control model contained substantial multicollinearity among the nuisance predictors, with a maximum visual-predictor VIF of 28.41. Although the TRIBE term itself showed low collinearity, high covariance among the visual controls limits interpretation of their individual regression coefficients and may reduce precision in the broader model. This caution is particularly relevant because the Study 2 conditional temporal-surrogate test for the TRIBE coefficient did not reach significance (*p* = .077), despite the pooled coefficient and both study-level estimates remaining negative.

### 4.3 Evaluating neural foundation models with independent EEG

Beyond the specific visual-motion results, these findings illustrate how independent neurophysiological data can contribute to evaluating neural foundation models. Validation against fMRI assesses correspondence with the measurement modality that TRIBE was trained to predict; comparison with independently collected EEG asks whether any of the resulting stimulus-linked structure is also detectable through a different physiological measure. The visual findings provide selective evidence for such correspondence, including associations that remain after adjustment for the measured visual properties. The unsupported primary auditory TRIBE pathway and speech-to-EEG mappings are also informative because cross-modal evaluation should identify the limits of model correspondence, not only its successes. This approach may help guide more comprehensive evaluations of in silico cortical predictions, but it does not demonstrate that TRIBE has learned modality-invariant neural representations or that it simulates human brain physiology.

Also, an AI model of the brain brings human and machine into direct contact; TRIBE was first trained from, and is now evaluated against, human brain activity. On that reading, the convergence observed for visual motion identifies aspects of predicted cortical activity that correspond with independently measured human EEG, while the divergence identifies where such correspondence remains unestablished. The comparison resembles an imitation game (Turing, 1950) applied to brain activity instead of conversation, in line with proposals that a model be held to the standard of being indistinguishable from a brain (Feather et al., 2025). In the present study, this correspondence was selective: a model trained on more than 1,000 hours of human fMRI corresponded modestly with EEG in visual pathways but not demonstrably in the predefined primary acoustic and speech-related pathways. Human observers, early neural responses, and large language models have likewise been found to rely on partially distinct cues when evaluating the same AI-generated and human-created images (Torrence et al., 2026). Part of the divergence may reflect the different signals captured by fMRI and EEG rather than a shortfall of the model. Furthermore, systems can grow more capable while becoming less brain-like (Linsley et al., 2023), so distance from the brain is not distance from capability, and the capability gap may narrow or even reverse as such models develop. Repeating comparisons of this kind over time could help establish whether correspondence with independent neural measurements improves as such models develop.

### 4.4 Additional visual findings and between-trailer variability

The frame-change findings indicate that the visual results were not limited entirely to the motion-energy pathway. Frame-to-frame change was positively associated with early visual cortex TRIBE activity in all 18 trailers and with occipital theta across both studies. Several predefined secondary visual mappings also survived correction, including motion energy with occipital theta, frame change with occipital beta, visual contrast with occipital beta, and visual entropy with parietal alpha. At the same time, other plausible visual mappings were unsupported. Motion energy did not show a reliable association with occipital alpha, and several luminance- and cut-related EEG relationships did not survive correction. The visual findings therefore show structured selectivity rather than a nonspecific correspondence between all visual features, model outputs, and posterior EEG measures.

The exploratory between-trailer analysis provided a complementary assessment of whether stimulus variability helps account for differences in cross-modal correspondence. Motion variability was not demonstrably related to variability in TRIBE motion-sensitive visual predictions, variability in group-average occipital beta, or the magnitude of negative TRIBE–beta correspondence after correction for the three exploratory tests. These findings do not imply that correspondence is invariant across trailers: only 18 nonrandomly selected stimuli were available, confidence intervals were wide, and some individual trailers influenced the exploratory estimates. Temporal feature tracking within a trailer and differences in the magnitude or variability of signals between trailers are distinct properties, so these between-trailer null results do not contradict the primary within-trailer findings.

The positive secondary association between mean motion energy and mean TRIBE output is informative about the model’s normalized predictions but should not be interpreted as a relationship with absolute cortical activation. Mean motion was not reliably related to mean beta power. Furthermore, differences in the temporal *SD* of group-average beta may arise partly from unequal numbers of EEG participants and the reliability of shared responses, rather than stimulus content alone. Between-trailer optical-flow measures are also sensitive to frame rate and image geometry. These factors, together with the limited stimulus sample and approximate study-stratified inference, restrict mechanistic interpretation of the exploratory results.

### 4.5 Acoustic and speech-related findings

The acoustic findings were less consistent. The primary hypothesis linking audio RMS to TRIBE auditory cortex activity was unsupported in both the raw and HRF-convolved representations, and the primary association between audio RMS and temporal theta EEG did not survive correction despite a nominal pooled *p*-value below .05. Secondary analyses identified negative associations of audio flux with temporal theta and temporal beta and of audio RMS with temporal beta. These findings suggest that electrophysiological sensitivity to the acoustic properties of the trailers may depend more on changing spectral structure than on overall amplitude, but this interpretation remains preliminary. The supported acoustic associations were secondary, were not accompanied by the same incremental modeling used for the visual pathway and did not provide a comparably coherent stimulus-to-model-to-EEG pattern.

Language-related findings require a more cautious interpretation. Following correction of the transcript-construction issue, speech fraction and word rate were positively associated with several TRIBE predictions in language-related cortical regions across the 16 trailers with available speech timing. However, none of the predefined speech- or word-rate-to-temporal EEG associations survived multiple-comparison correction. The remaining two trailers, *A Quiet Place: Day One* and *Longlegs*, contained no spoken words and were therefore excluded from analyses involving speech-derived features. Although the TRIBE results demonstrate correspondence between linguistic stimulus features and model-predicted cortical activity, they do not provide independent electrophysiological validation of language-related cortical dynamics. The absence of corresponding EEG associations limited temporal scalp coverage, and reliance on transcript-derived features warrants caution when interpreting these findings.

### 4.6 Limitations and future directions

Several broader limitations should be considered when evaluating the study. First, the 2,152 aligned 1-s windows were temporally dependent observations nested within trailers rather than independent replicates. Inference therefore relied on within-trailer effects, equal-trailer summaries, trailer-preserving temporal surrogates, multiplicity correction, and leave-one-trailer-out sensitivity rather than treating individual seconds as independent observations.

Second, the TRIBE predictions and EEG data came from different participant populations. The study therefore evaluates convergence at the level of stimulus-linked population dynamics and cannot establish within-person multimodal coupling.

Third, scalp EEG provides limited spatial specificity, particularly with a 32-channel montage, and the predefined scalp regions should not be interpreted as direct measurements of the cortical ROIs represented by TRIBE.

Fourth, the temporal scalp region contained only T7 and T8, resulting in lower spatial sampling and potentially different signal-to-noise characteristics than the larger frontal, central, parietal, and occipital groupings. This asymmetry may have reduced sensitivity to some temporal-lobe spectral effects and should be considered when interpreting the comparatively weaker acoustic and speech-related EEG findings.

Fifth, the present work was designed as an explanatory cross-modal comparison rather than a formal predictive validation study. The incremental R-squared values are in-sample quantities, and no stimulus-isolated cross-validated R-squared was estimated. Although leave-one-trailer-out summaries showed that the direction of the principal visual effects was not driven by any single trailer, those analyses are robustness checks rather than out-of-sample prediction tests. Future work could explicitly evaluate predictive generalization using held-out trailers, provided that training and testing remain separated at the stimulus level to avoid temporal leakage across autocorrelated windows. Such analyses would address a different question from the present study: whether the observed correspondence can be used to predict unseen EEG responses rather than whether the two modalities show reproducible statistical alignment within the tested stimuli.

Sixth, the present analyses were confined to neural measures. Studies of responses to AI-generated content indicate that neural measures can register what self-report does not, and that the two can diverge (Horowicz et al., 2025; Torrence et al., 2024, 2026). Whether model-predicted cortical activity tracks what viewers report about a trailer, what their brains register, or both therefore remains open; future analysis incorporating the self-report measures collected in these studies would allow in silico predictions to be evaluated in relation to viewers’ subjective experiences.

Finally, the present stimulus set consisted of commercially produced movie trailers, which are deliberately edited to contain rapid changes in visual content, sound, and narrative structure. This makes them useful for studying temporally rich audiovisual processing but may also limit generalization to other naturalistic contexts, including longer-form films, conversational speech, unedited real-world scenes, or slower sensory environments. Replication across different stimulus classes, additional model architectures, and larger EEG montages would be necessary to determine whether the selective convergence observed here reflects a general property of in silico cortical models or a narrower feature of this model-stimulus combination.

These limitations define the scope of the present conclusions. The results do not establish causal mediation from stimulus features through TRIBE predictions to EEG, direct physiological equivalence between fMRI-derived model outputs and electrophysiological oscillations, neural-source identity, or held-out predictive performance. They also do not show that in silico cortical models broadly reproduce human electrophysiology across sensory domains. Instead, the data provide evidence that some predicted cortical dynamics, particularly those related to changing visual input, show modest but reproducible stimulus-linked correspondence with group-average EEG under a predefined analysis framework that also contained unsupported hypotheses.

### 4.7 Conclusion

The present findings support a cautious view of cross-modal convergence between in silico cortical dynamics and human EEG. The strongest evidence was observed in visual pathways, where physical motion, TRIBE motion-sensitive visual cortex activity, and occipital beta showed a consistent pattern across two independent trailer sets, and the TRIBE signal retained incremental association after measured visual properties were considered. Frame-change and several additional visual relationships provided further evidence of sensitivity to dynamic visual structure. At the same time, effect sizes were modest, participant-level sensitivity was weaker than the group-average pattern, acoustic findings were mixed, language-to-EEG correspondence remains unsupported, and several predefined hypotheses were unsupported. Cross-modal convergence in the present data is therefore best characterized as selective and limited rather than as general validation or physiological equivalence between model-predicted cortical activity and human EEG. The contrast between supported visual findings and unsupported pathways illustrates why cross-modal evaluation should characterize both where a model aligns with independent neurophysiology and where such alignment remains unestablished.

More broadly, this study illustrates how independently collected physiological data can be used to assess the limits of in silico models trained on another measurement modality. For neuroscience and AI research alike, such cross-modal evaluation can enrich model-brain comparisons. Humans have historically measured our species’ intelligence by the sophistication of the tools we used, but in the development of neural foundation models, the roles are being reversed in certain respects: the human brain has become the standard against which the outputs of these models can be evaluated.

## Declaration of the use of AI

The AI tools used were OpenAI Codex (GPT-5.6 Sol, GPT-6.1 Sol, and GPT-6 Astra), OpenAI ChatGPT (GPT-6 and GPT-6.2), and Anthropic Claude Fable 5.2. Codex was used to assist with Git repository organization, analysis script development and verification, and programmatic figure generation and revision. ChatGPT was used to improve the clarity and readability of selected portions of the manuscript. Claude was used to assist in generating the schematic visualizations in Figure 2. All AI-assisted analysis code was reviewed and verified by RDT before executing the analyses. Both authors reviewed and approved the AI-assisted content and take full responsibility for the accuracy, integrity, and interpretation of the reported findings.

## Data and Code Availability

The derived group-level data, analysis scripts, figure-generation code, and associated documentation necessary to reproduce the reported analyses and figures will be made publicly available through a GitHub repository following peer review, manuscript finalization, and publication.

## Author Contributions

RDT: Conceptualization, Data curation, Formal analysis, Investigation, Methodology, Project administration, Software, Validation, Visualization, Writing – original draft, Writing – review & editing.

SBB: Conceptualization, Funding acquisition, Resources, Supervision, Validation, Visualization, Writing – original draft, Writing – review & editing.

Both authors critically reviewed the manuscript and approved the final version for submission.

## Acknowledgments

The authors thank Kailey Dougherty for her contributions to participant recruitment, scheduling, data collection, and research data management and Nathan Tenhundfeld for his thoughtful comments and edits.

## Supplementary Figure Captions — Exploratory Between-Trailer Analyses

**Supplementary Figure E1.**
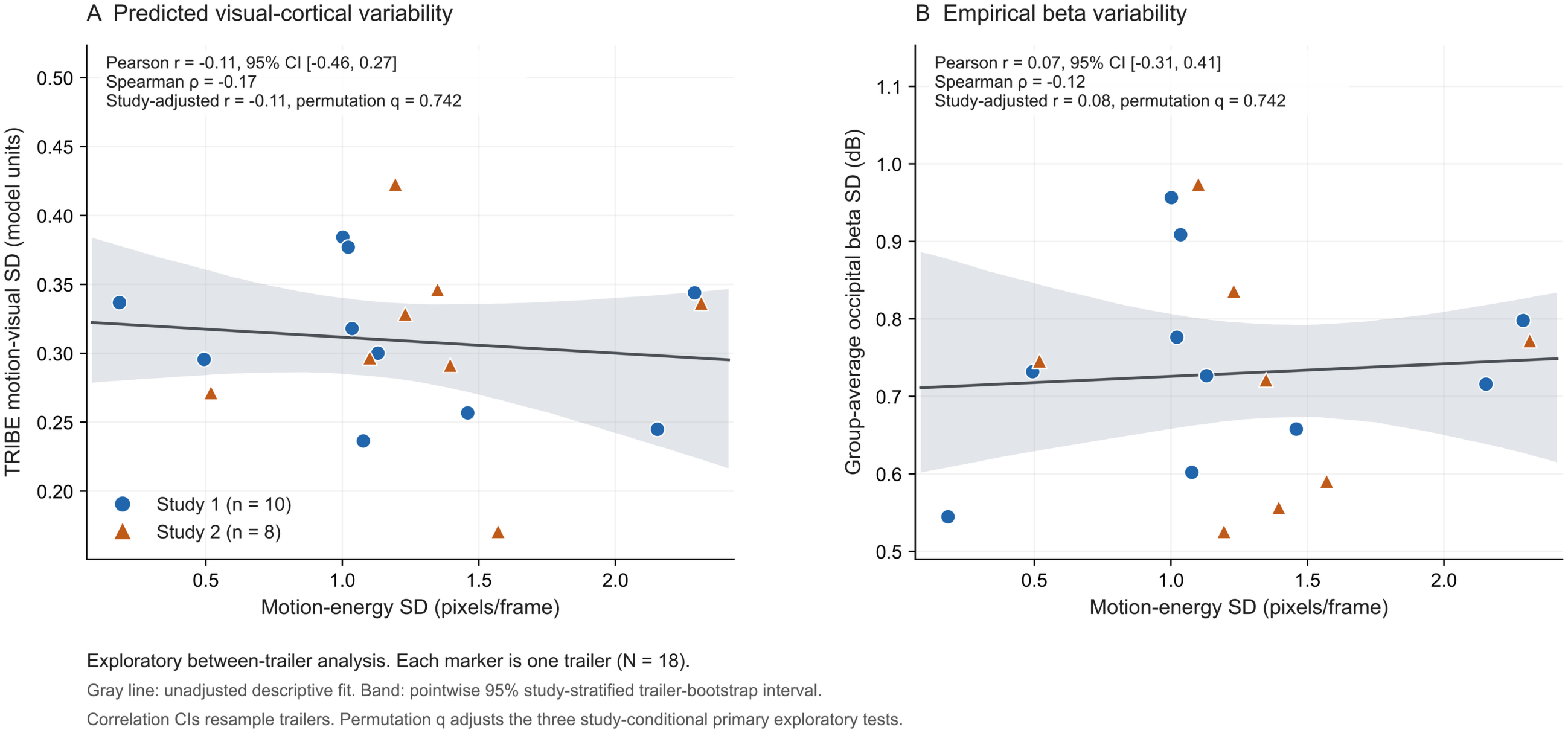
Motion variability and neural variability across trailers. Each point represents one trailer (Study 1, *n* = 10; Study 2, *n* = 8). (A) Within-trailer standard deviation (*SD*) of raw optical-flow motion energy versus *SD* of TRIBE motion-sensitive visual ROI output (normalized model units). (B) Motion-energy *SD* versus *SD* of group-average occipital beta power (dB). Lines represent unadjusted descriptive linear fits; shaded regions are pointwise 95% study-stratified trailer-bootstrap bands for the fitted mean. Displayed Pearson correlations and bootstrap confidence intervals are marginal, whereas permutation *q* values apply to study-adjusted associations in the three-test primary exploratory family. Neither relationship survived FDR correction.

**Supplementary Figure E2.**
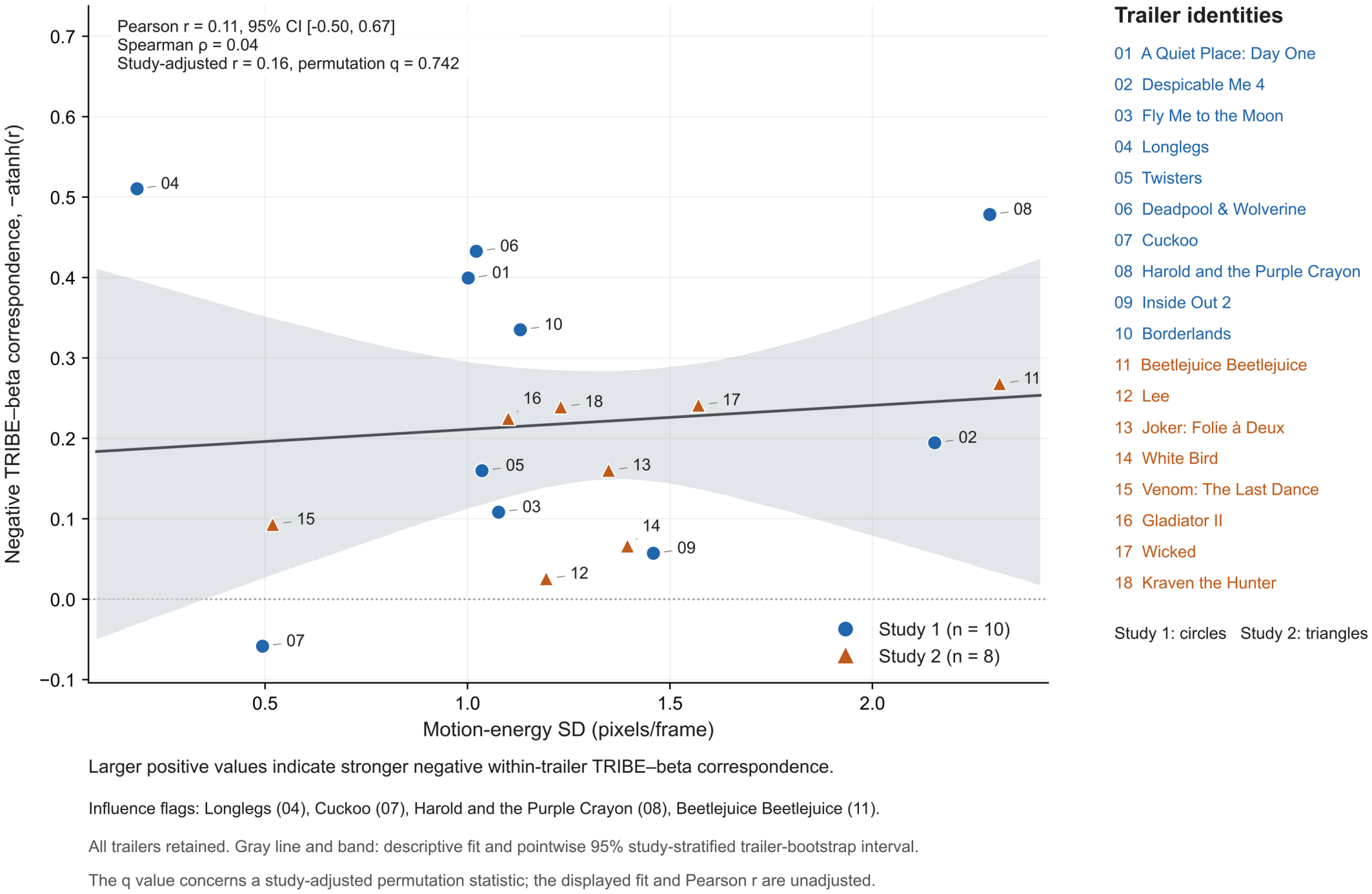
Motion variability and cross-modal correspondence strength. Each marker represents one of 18 trailers, identified by its study and trailer number. The horizontal axis shows the *SD* of raw motion energy; the vertical axis shows negative Fisher-transformed within-trailer TRIBE motion-sensitive visual–occipital beta correlation, −atanh(*r*), with larger positive values indicating stronger negative correspondence. The fitted line is unadjusted, and the band is a pointwise 95% study-stratified trailer-bootstrap band. The displayed pooled Pearson correlation is marginal; the permutation *q* value is study-adjusted. Influential cases were retained. The association did not survive FDR correction.

**Supplementary Figure E3.**
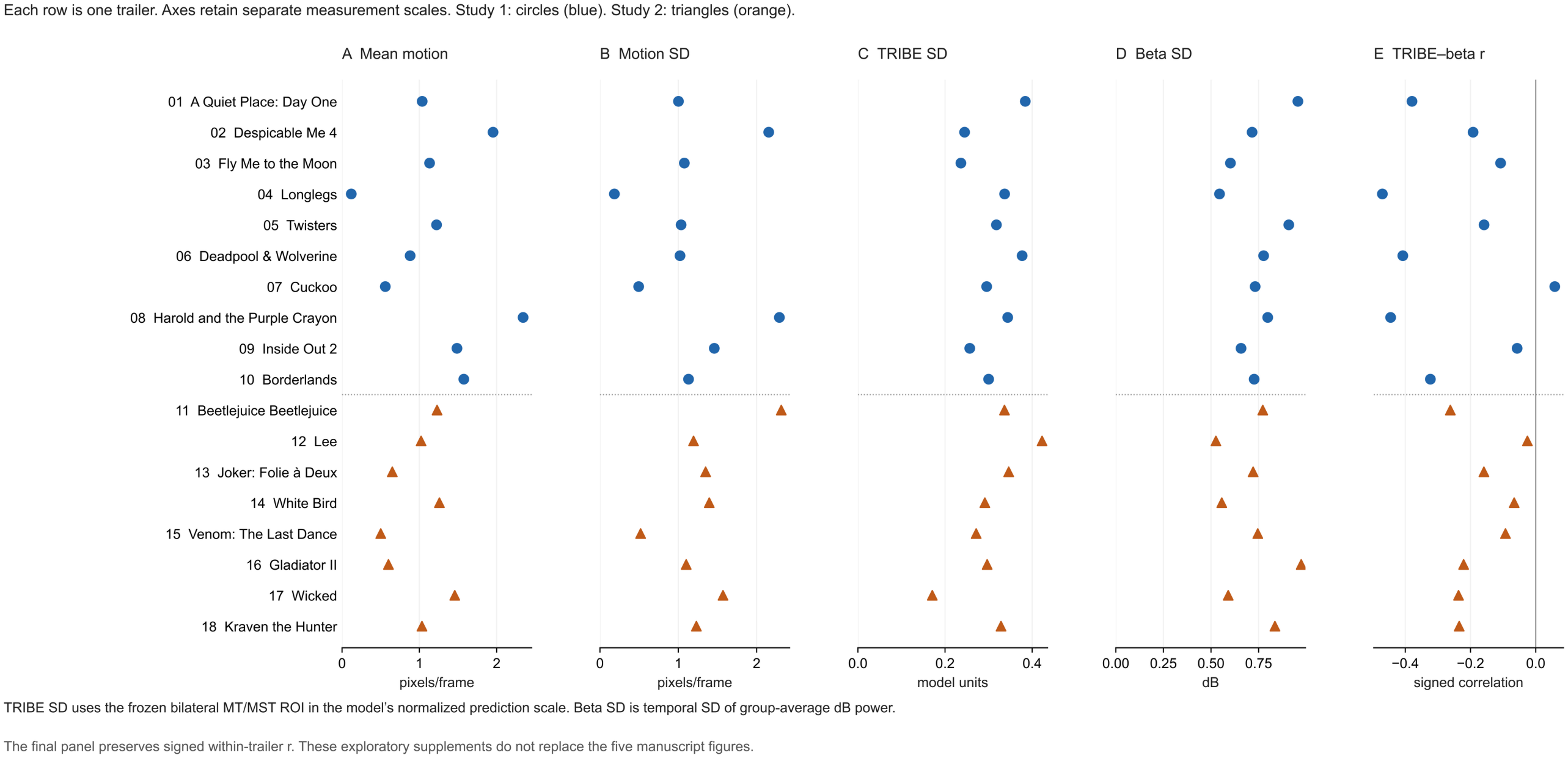
Descriptive motion and neural characteristics of the 18 trailers. Panels show mean motion energy, motion-energy *SD*, predicted TRIBE motion-sensitive visual *SD*, group-average occipital beta *SD*, and the signed within-trailer TRIBE–beta Pearson correlation. Points represent trailers grouped by EEG study; the scales differ across panels and should not be compared as commensurate units. TRIBE variability is in normalized model units; beta variability is measured in dB. This plot is descriptive and includes no additional inferential hypothesis tests.

**Table S1.**
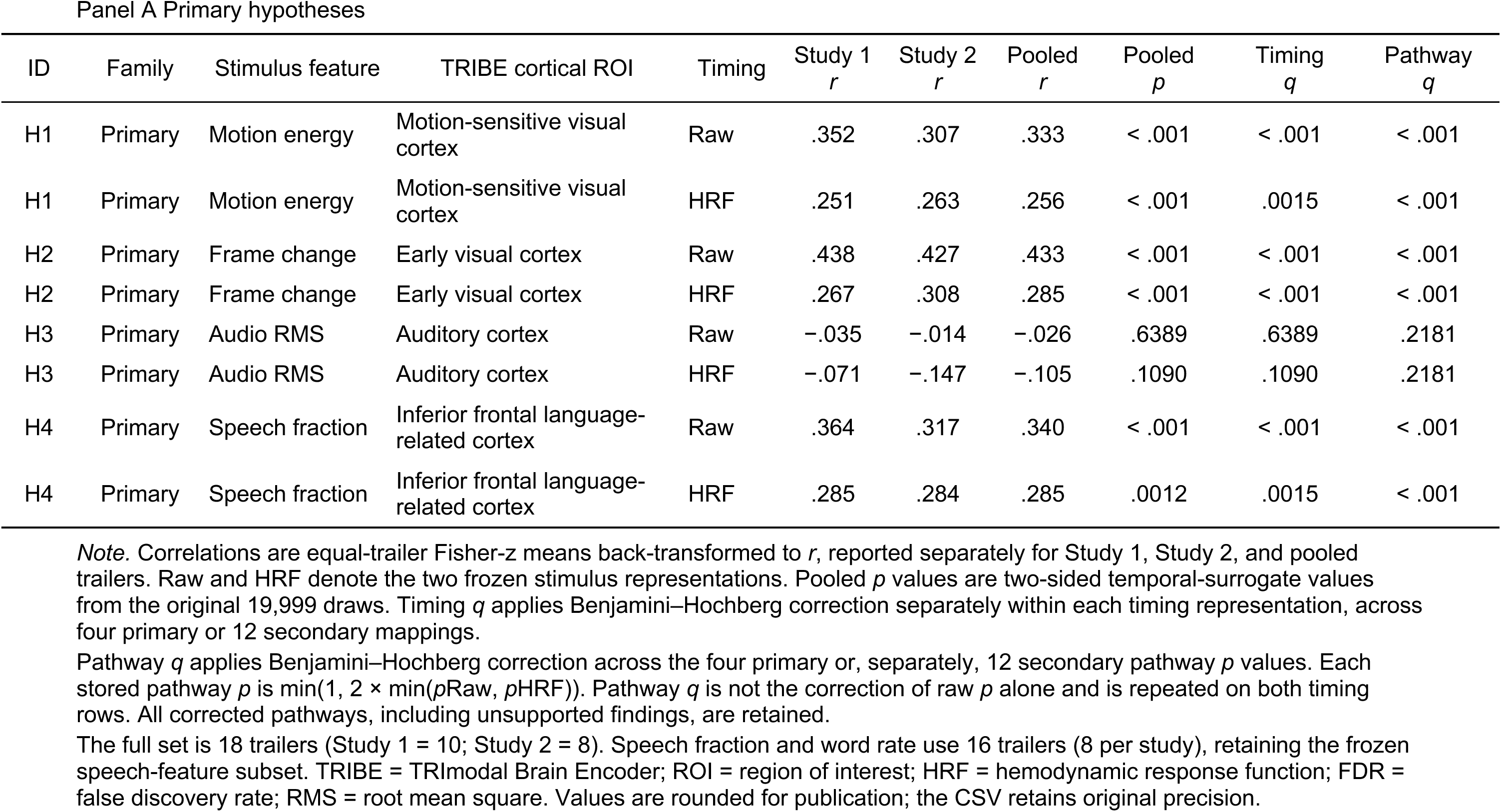
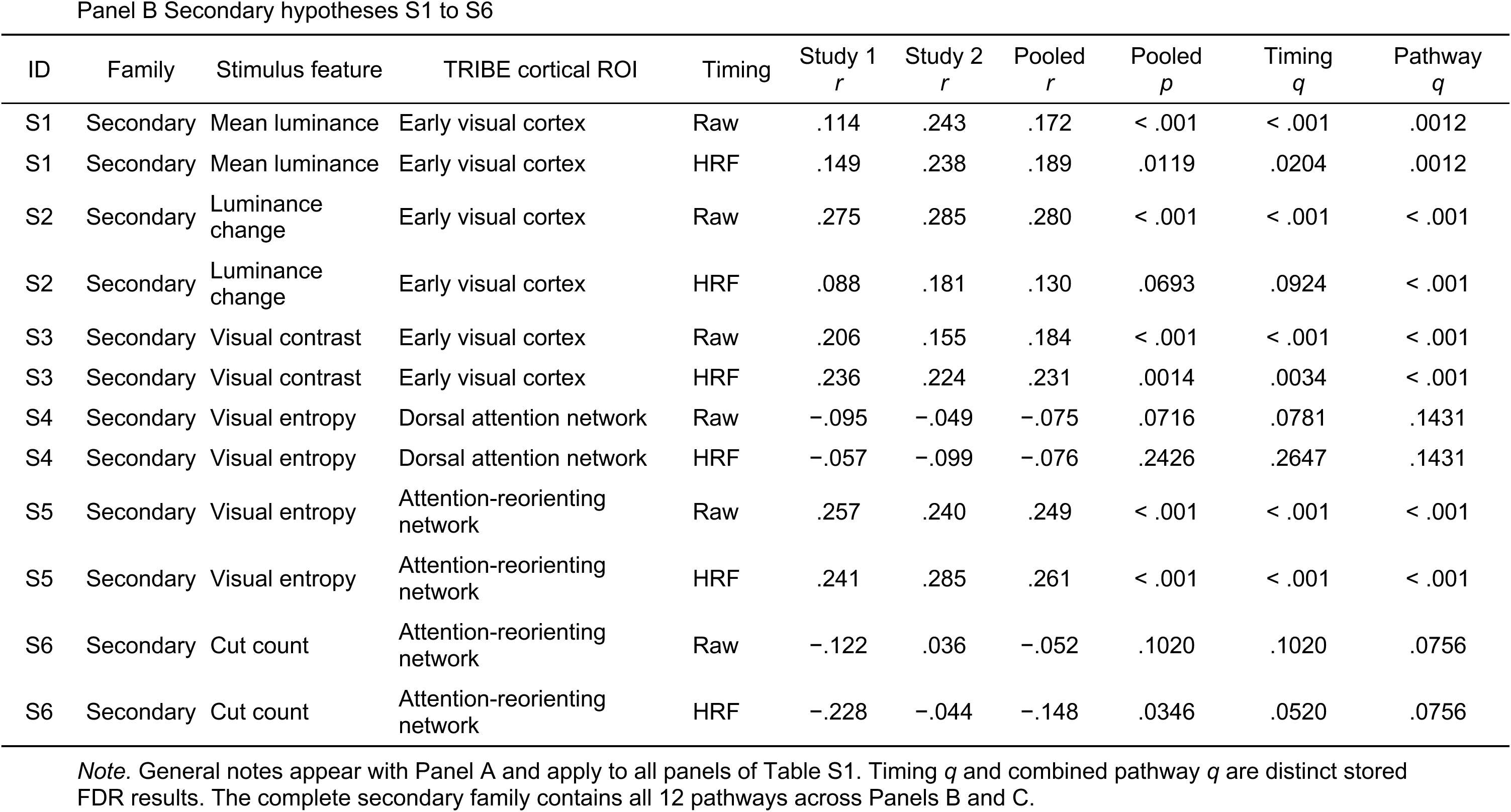
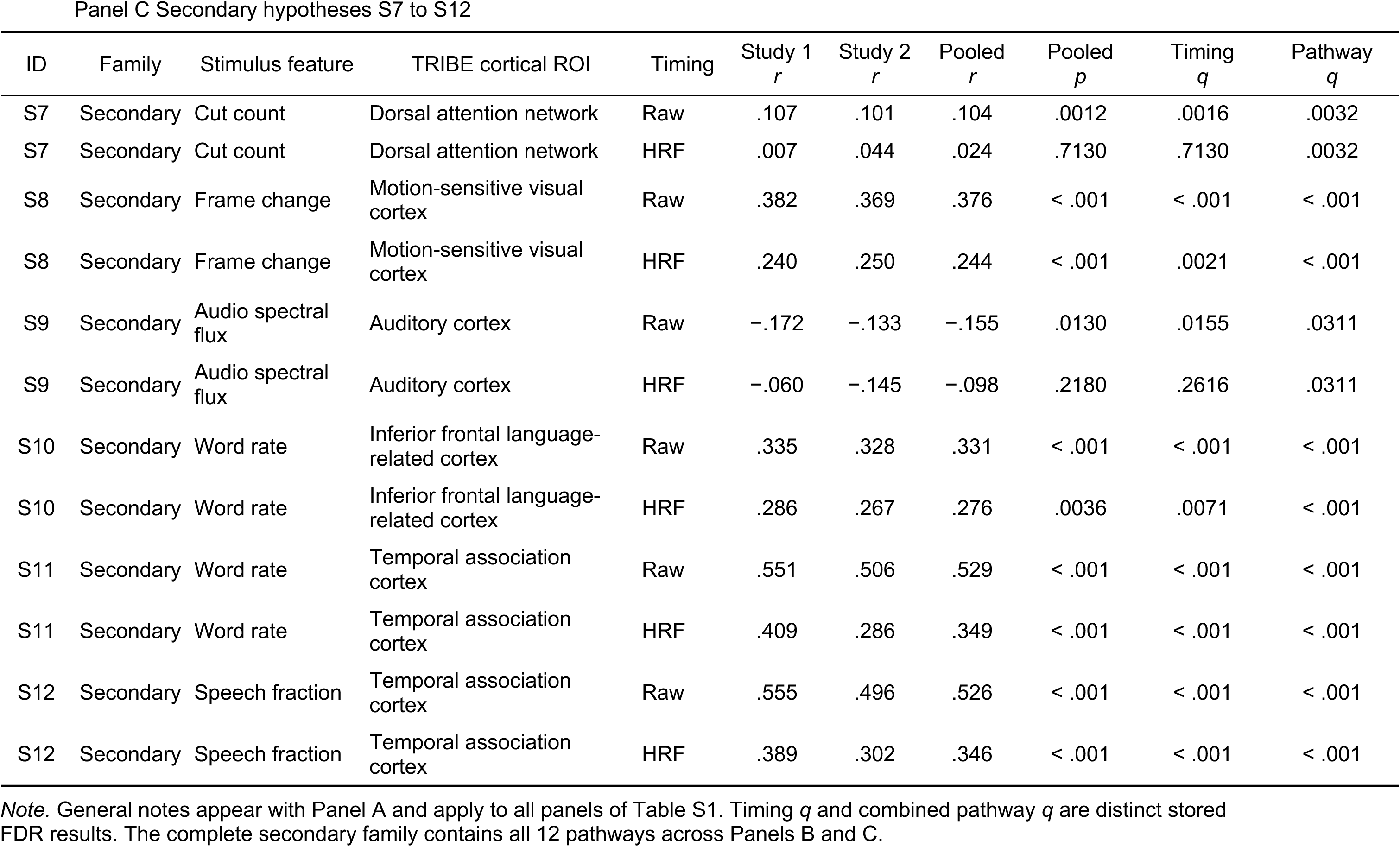
Predefined Associations Between Stimulus Features and TRIBE-Predicted Cortical Activity.

| ID | Family | Stimulus feature | TRIBE cortical ROI | Timing | Study 1<br>*r* | Study 2<br>*r* | Pooled<br>*r* | Pooled<br>*p* | Timing<br>*q* | Pathway<br>*q* |
|---|---|---|---|---|---|---|---|---|---|---|
| H1 | Primary | Motion energy | Motion-sensitive visual cortex | Raw | .352 | .307 | .333 | < .001 | < .001 | < .001 |
| H1 | Primary | Motion energy | Motion-sensitive visual cortex | HRF | .251 | .263 | .256 | < .001 | .0015 | < .001 |
| H2 | Primary | Frame change | Early visual cortex | Raw | .438 | .427 | .433 | < .001 | < .001 | < .001 |
| H2 | Primary | Frame change | Early visual cortex | HRF | .267 | .308 | .285 | < .001 | < .001 | < .001 |
| H3 | Primary | Audio RMS | Auditory cortex | Raw | −.035 | −.014 | −.026 | .6389 | .6389 | .2181 |
| H3 | Primary | Audio RMS | Auditory cortex | HRF | −.071 | −.147 | −.105 | .1090 | .1090 | .2181 |
| H4 | Primary | Speech fraction | Inferior frontal language-related cortex | Raw | .364 | .317 | .340 | < .001 | < .001 | < .001 |
| H4 | Primary | Speech fraction | Inferior frontal language-related cortex | HRF | .285 | .284 | .285 | .0012 | .0015 | < .001 |
| ID | Family | Stimulus feature | TRIBE cortical ROI | Timing | Study 1<br>*r* | Study 2<br>*r* | Pooled<br>*r* | Pooled<br>*p* | Timing<br>*q* | Pathway<br>*q* |
| S1 | Secondary | Mean luminance | Early visual cortex | Raw | .114 | .243 | .172 | < .001 | < .001 | .0012 |
| S1 | Secondary | Mean luminance | Early visual cortex | HRF | .149 | .238 | .189 | .0119 | .0204 | .0012 |
| S2 | Secondary | Luminance change | Early visual cortex | Raw | .275 | .285 | .280 | < .001 | < .001 | < .001 |
| S2 | Secondary | Luminance change | Early visual cortex | HRF | .088 | .181 | .130 | .0693 | .0924 | < .001 |
| S3 | Secondary | Visual contrast | Early visual cortex | Raw | .206 | .155 | .184 | < .001 | < .001 | < .001 |
| S3 | Secondary | Visual contrast | Early visual cortex | HRF | .236 | .224 | .231 | .0014 | .0034 | < .001 |
| S4 | Secondary | Visual entropy | Dorsal attention network | Raw | −.095 | −.049 | −.075 | .0716 | .0781 | .1431 |
| S4 | Secondary | Visual entropy | Dorsal attention network | HRF | −.057 | −.099 | −.076 | .2426 | .2647 | .1431 |
| S5 | Secondary | Visual entropy | Attention-reorienting network | Raw | .257 | .240 | .249 | < .001 | < .001 | < .001 |
| S5 | Secondary | Visual entropy | Attention-reorienting network | HRF | .241 | .285 | .261 | < .001 | < .001 | < .001 |
| S6 | Secondary | Cut count | Attention-reorienting network | Raw | −.122 | .036 | −.052 | .1020 | .1020 | .0756 |
| S6 | Secondary | Cut count | Attention-reorienting network | HRF | −.228 | −.044 | −.148 | .0346 | .0520 | .0756 |
| ID | Family | Stimulus feature | TRIBE cortical ROI | Timing | Study 1<br>*r* | Study 2<br>*r* | Pooled<br>*r* | Pooled<br>*p* | Timing<br>*q* | Pathway<br>*q* |
| S7 | Secondary | Cut count | Dorsal attention network | Raw | .107 | .101 | .104 | .0012 | .0016 | .0032 |
| S7 | Secondary | Cut count | Dorsal attention network | HRF | .007 | .044 | .024 | .7130 | .7130 | .0032 |
| S8 | Secondary | Frame change | Motion-sensitive visual cortex | Raw | .382 | .369 | .376 | < .001 | < .001 | < .001 |
| S8 | Secondary | Frame change | Motion-sensitive visual cortex | HRF | .240 | .250 | .244 | < .001 | .0021 | < .001 |
| S9 | Secondary | Audio spectral flux | Auditory cortex | Raw | −.172 | −.133 | −.155 | .0130 | .0155 | .0311 |
| S9 | Secondary | Audio spectral flux | Auditory cortex | HRF | −.060 | −.145 | −.098 | .2180 | .2616 | .0311 |
| S10 | Secondary | Word rate | Inferior frontal language-related cortex | Raw | .335 | .328 | .331 | < .001 | < .001 | < .001 |
| S10 | Secondary | Word rate | Inferior frontal language-related cortex | HRF | .286 | .267 | .276 | .0036 | .0071 | < .001 |
| S11 | Secondary | Word rate | Temporal association cortex | Raw | .551 | .506 | .529 | < .001 | < .001 | < .001 |
| S11 | Secondary | Word rate | Temporal association cortex | HRF | .409 | .286 | .349 | < .001 | < .001 | < .001 |
| S12 | Secondary | Speech fraction | Temporal association cortex | Raw | .555 | .496 | .526 | < .001 | < .001 | < .001 |
| S12 | Secondary | Speech fraction | Temporal association cortex | HRF | .389 | .302 | .346 | < .001 | < .001 | < .001 |

*Note.* Correlations are equal-trailer Fisher-z means back-transformed to *r*, reported separately for Study 1, Study 2, and pooled trailers. Raw and HRF denote the two frozen stimulus representations. Pooled *p* values are two-sided temporal-surrogate values from the original 19,999 draws. Timing *q* applies Benjamini–Hochberg correction separately within each timing representation, across four primary or 12 secondary mappings.
Pathway *q* applies Benjamini–Hochberg correction across the four primary or, separately, 12 secondary pathway *p* values. Each stored pathway *p* is min(1, 2 × min(*p*Raw, *p*HRF)). Pathway *q* is not the correction of raw *p* alone and is repeated on both timing rows. All corrected pathways, including unsupported findings, are retained.
The full set is 18 trailers (Study 1 = 10; Study 2 = 8). Speech fraction and word rate use 16 trailers (8 per study), retaining the frozen speech-feature subset. TRIBE = TRImodal Brain Encoder; ROI = region of interest; HRF = hemodynamic response function; FDR = false discovery rate; RMS = root mean square. Values are rounded for publication; the CSV retains original precision.
*Note.* General notes appear with Panel A and apply to all panels of Table S1. Timing *q* and combined pathway *q* are distinct stored FDR results. The complete secondary family contains all 12 pathways across Panels B and C.
*Note.* General notes appear with Panel A and apply to all panels of Table S1. Timing *q* and combined pathway *q* are distinct stored FDR results. The complete secondary family contains all 12 pathways across Panels B and C.

**Table S2.** Predefined Associations Between Stimulus Features and EEG Spectral Activity.

| ID | Family | Stimulus feature | EEG scalp region | Band | Study 1 *r* | Study 2 *r* | Pooled *r* | Pooled *p* | FDR *q* |
|---|---|---|---|---|---|---|---|---|---|
| H1 | Primary | Motion energy | Occipital | Beta | −.148 | −.097 | −.125 | < .001 | < .001 |
| H2 | Primary | Frame change | Occipital | Theta | .107 | .135 | .120 | < .001 | < .001 |
| H3 | Primary | Audio RMS | Temporal | Theta | −.111 | −.014 | −.068 | .0413 | .055 |
| H4 | Primary | Speech fraction | Temporal | Theta | .072 | −.021 | .025 | .4892 | .489 |
| S1 | Secondary | Motion energy | Occipital | Alpha | .005 | −.032 | −.011 | .7055 | .838 |
| S2 | Secondary | Motion energy | Occipital | Theta | .122 | .161 | .140 | < .001 | < .001 |
| S3 | Secondary | Frame change | Occipital | Alpha | −.025 | −.079 | −.049 | .0868 | .150 |
| S4 | Secondary | Frame change | Occipital | Beta | −.129 | −.081 | −.107 | < .001 | < .001 |
| S5 | Secondary | Mean luminance | Occipital | Alpha | .058 | .043 | .051 | .1084 | .172 |
| S6 | Secondary | Luminance change | Occipital | Theta | .075 | .019 | .050 | .0614 | .118 |
| S7 | Secondary | Luminance change | Occipital | Beta | .036 | .016 | .027 | .2871 | .390 |
| S8 | Secondary | Visual contrast | Occipital | Alpha | .077 | .073 | .075 | .0242 | .058 |
| S9 | Secondary | Visual contrast | Occipital | Beta | −.153 | −.057 | −.111 | < .001 | < .001 |
| ID | Family | Stimulus feature | EEG scalp region | Band | Study 1 *r* | Study 2 *r* | Pooled *r* | Pooled *p* | FDR *q* |
| S10 | Secondary | Visual entropy | Parietal | Alpha | −.134 | −.149 | −.141 | < .001 | < .001 |
| S11 | Secondary | Visual entropy | Occipital | Alpha | .020 | −.016 | .004 | .8799 | .9216 |
| S12 | Secondary | Cut count | Parietal | Theta | .075 | .032 | .056 | .0303 | .0641 |
| S13 | Secondary | Cut count | Occipital | Theta | .033 | −.026 | .007 | .7909 | .8839 |
| S14 | Secondary | Audio spectral flux | Temporal | Theta | −.154 | −.084 | −.123 | .0012 | .0040 |
| S15 | Secondary | Audio RMS | Temporal | Beta | −.123 | −.099 | −.113 | .0029 | .0080 |
| S16 | Secondary | Audio spectral flux | Temporal | Beta | −.159 | −.182 | −.169 | < .001 | .0023 |
| S17 | Secondary | Speech fraction | Temporal | Beta | −.035 | −.044 | −.040 | .3226 | .4087 |
| S18 | Secondary | Word rate | Temporal | Theta | .073 | −.005 | .034 | .2597 | .3796 |
| S19 | Secondary | Word rate | Temporal | Beta | −.019 | .012 | −.003 | .9215 | .9216 |

*Note.* All mappings use raw, zero-lag stimulus features. Correlations are equal-trailer Fisher-z means back-transformed to *r*. Pooled *p* values are the original two-sided temporal-surrogate values from 19,999 draws. FDR *q* values use Benjamini–Hochberg correction separately across four primary and 19 secondary mappings. Panel division does not change either correction family.
The full set is 18 trailers (Study 1 = 10; Study 2 = 8). Speech fraction and word rate use the original 16-trailer subset (8 per study); *A Quiet Place: Day One* and *Longlegs* remain excluded from speech-feature mappings. Theta = 4–7 Hz, alpha = 8–12 Hz, and beta = 13–30 Hz. EEG features retain their original dB scale. EEG = electroencephalography; FDR = false discovery rate; RMS = root mean square. The primary audio-RMS–temporal-theta mapping has nominal *p* = .041 but adjusted *q* = .055 and remains unsupported. Speech-fraction–temporal-theta is also unsupported. All supported and unsupported mappings are shown. The CSV retains original precision.
*Note.* General notes appear with Panel A and apply to all panels of Table S2. All 19 secondary mappings retain their single original FDR family across panels.

**Table S3.** Exploratory Between-Trailer Associations of Visual-Motion Characteristics with TRIBE and EEG Responses.

| Comparison | Predictor | Outcome | Pearson *r* | Spearman ρ | 95% CI for Pearson *r* | Study-adjusted *r* | Permutation *p* | FDR *q* |
|---|---|---|---|---|---|---|---|---|
| Q1 | Motion-energy SD | TRIBE motion-visual SD | −.112 | −.172 | [−.462, .268] | −.111 | .6532 | .7424 |
| Q2 | Motion-energy SD | Group-average occipital beta SD | .069 | −.125 | [−.315, .408] | .084 | .7424 | .7424 |
| Q3 | Motion-energy SD | Negative TRIBE–beta correspondence strength | .107 | .038 | [−.497, .667] | .156 | .5815 | .7424 |
| S1 | Mean motion energy | Mean TRIBE motion-visual model output | .610 | .680 | [.298, .928] | .575 | .0172 | .0345 |
| S2 | Mean motion energy | Mean occipital beta | −.125 | −.166 | [−.550, .336] | .109 | .6730 | .6730 |

*Note.* Each trailer contributes one observation: *N* = 18 (Study 1 = 10; Study 2 = 8). Pearson *r*, Spearman ρ, and the Pearson CI are unadjusted marginal summaries. The 95% percentile CI resamples paired trailers within study with 20,000 draws. The study-adjusted *r* instead residualizes both variables against the study indicator. Its two-sided *p* uses 49,999 within-study permutations. The permutation *p* does not directly test the displayed marginal Pearson *r*.
Q1–Q3 form the three-test primary exploratory FDR family; S1–S2 form a separate two-test secondary exploratory family. All five comparisons are exploratory and outside the manuscript’s original predefined families. Correspondence strength is −atanh(the original signed within-trailer TRIBE–occipital-beta *r*); larger positive values mean stronger negative correspondence.
Motion energy derives from dense optical flow. TRIBE output is in normalized model units, not absolute BOLD activation units. Occipital beta is group-average 13–30 Hz power in dB. Its temporal SD can depend on the number of contributing participants. The supported secondary mean-motion–mean-TRIBE association concerns model output only. Nonsignificant results do not establish equivalence or independence. See Supplementary Figures E1–E3.
TRIBE = TRImodal Brain Encoder; EEG = electroencephalography; ROI = region of interest; HRF = hemodynamic response function; FDR = false discovery rate; SD = standard deviation; CI = confidence interval; BOLD = blood oxygen level dependent. S3 comparison IDs S1–S2 belong only to this exploratory analysis. The CSV retains original precision.

**Table S4.** Anatomical Definitions of TRIBE Cortical Regions of Interest.

| **Cortical ROI** | **Original analysis identifier** | **Constituent HCP-MMP1 parcels** | **Hemisphere** | **Number of parcels** | **Number of vertices** | **Analytic role** |
|---|---|---|---|---|---|---|
| Early visual cortex | early_visual | V1; V2; V3; V4 | Bilateral | 4 | 1,328 | Stimulus-to-TRIBE |
| Motion-sensitive visual cortex | motion_visual | MT; MST | Bilateral | 2 | 83 | Stimulus-to-TRIBE |
| Auditory cortex | auditory | A1; LBelt; MBelt; PBelt; RI; A4; A5 | Bilateral | 7 | 590 | Stimulus-to-TRIBE |
| Temporal association cortex | temporal_association | STSda; STSdp; STSva; STSvp; STGa | Bilateral | 5 | 452 | Stimulus-to-TRIBE |
| Inferior frontal language-related cortex | inferior_frontal_language | 44; 45; IFSa; IFSp; 55b | Bilateral | 5 | 414 | Stimulus-to-TRIBE |
| Dorsal attention network | dorsal_attention | FEF; LIPd; LIPv; VIP; MIP; AIP; IP0; IP1; IP2 | Bilateral | 9 | 951 | Stimulus-to-TRIBE |
| Attention-reorienting network | attention_reorienting | IFJa; IFJp; TPOJ1; TPOJ2; TPOJ3 | Bilateral | 5 | 422 | Stimulus-to-TRIBE |
| Medial prefrontal valuation regions | medial_prefrontal_valuation | 10r; 10v; 10d; 9m; p32; s32; a24; d32 | Bilateral | 8 | 610 | Broader analysis |
| Orbitofrontal cortex | orbitofrontal | OFC; pOFC; 13l | Bilateral | 3 | 325 | Broader analysis |
| Posterior cingulate cortex/precuneus | posterior_cingulate_precuneus | 7m; 31a; 31pd; 31pv; RSC; PCV | Bilateral | 6 | 493 | Broader analysis |
| Parahippocampal scene-related cortex | parahippocampal_scene | PHA1; PHA2; PHA3 | Bilateral | 3 | 194 | Broader analysis |

*Note.* ROIs are analysis-defined HCP-MMP1 groupings; their labels do not imply canonical or independently validated functional networks. Parcel counts denote distinct names per hemisphere (57 names; 114 hemisphere-specific memberships). Vertex counts are bilateral totals. Signals are unweighted means across selected vertices. Exact hemisphere-qualified labels, atlas indices and vertex assignments are provided in the CSV appendices. Stimulus-to-TRIBE indicates inclusion in the 16 predefined mappings. Broader analysis indicates other retained roles: targeted EEG comparisons for medial prefrontal, orbitofrontal and posterior cingulate groups, and the all-ROI framework for parahippocampal cortex. Medial prefrontal variability also enters a separate exploratory FAA-synchrony analysis.

**Table S5.** Predefined Stimulus-to-TRIBE ROI Mapping Inventory.

| **Hypothesis ID** | **Original hypothesis family** | **Stimulus feature** | **TRIBE ROI** | **Original analysis identifier** |
|---|---|---|---|---|
| H1 | Primary | Motion energy | Motion-sensitive visual cortex | motion_visual |
| H2 | Primary | Frame change | Early visual cortex | early_visual |
| H3 | Primary | Audio RMS (dBFS) | Auditory cortex | auditory |
| H4 | Primary | Speech fraction | Inferior frontal language-related cortex | inferior_frontal_language |
| S1 | Secondary | Mean luminance | Early visual cortex | early_visual |
| S2 | Secondary | Luminance change | Early visual cortex | early_visual |
| S3 | Secondary | Visual contrast | Early visual cortex | early_visual |
| S4 | Secondary | Visual entropy | Dorsal attention network | dorsal_attention |
| S5 | Secondary | Visual entropy | Attention-reorienting network | attention_reorienting |
| S6 | Secondary | Cut count | Attention-reorienting network | attention_reorienting |
| S7 | Secondary | Cut count | Dorsal attention network | dorsal_attention |
| S8 | Secondary | Frame change | Motion-sensitive visual cortex | motion_visual |
| S9 | Secondary | Audio spectral flux | Auditory cortex | auditory |
| S10 | Secondary | Word rate | Inferior frontal language-related cortex | inferior_frontal_language |
| S11 | Secondary | Word rate | Temporal association cortex | temporal_association |
| S12 | Secondary | Speech fraction | Temporal association cortex | temporal_association |

*Note.* The inventory preserves the original four-primary and 12-secondary stimulus-to-TRIBE families. Raw and HRF-convolved representations belong to the same predefined mappings and do not create additional anatomical groups. The pathway-level multiplicity correction is performed separately within the primary and secondary families. This inventory documents definitions and hypothesis structure; corrected statistical results remain in Supplementary Table S1.

**Table S6.** Movie Trailers, Analyzed Durations, and EEG Participant Contributions.

| **Movie trailer** | **Analyzed duration (s)** | **Complete 1-s windows** | **EEG participants (n)** | **Speech-feature timing** |
|---|---|---|---|---|
| **Study 1 (10 trailers; 40 unique EEG participants)** |  |  |  |  |
| *A Quiet Place: Day One* | 98 | 98 | 40 | No |
| *Despicable Me 4* | 146 | 146 | 39 | Yes |
| *Fly Me to the Moon* | 144 | 144 | 40 | Yes |
| *Longlegs* | 84 | 84 | 40 | No |
| *Twisters* | 119 | 119 | 40 | Yes |
| *Deadpool & Wolverine* | 158 | 158 | 40 | Yes |
| *Cuckoo* | 143 | 143 | 40 | Yes |
| *Harold and the Purple Crayon* | 122 | 122 | 40 | Yes |
| *Inside Out 2* | 144 | 144 | 38 | Yes |
| *Borderlands* | 172 | 172 | 40 | Yes |
| **Study 1 subtotal** | **1,330** | **1,330** | **—** | **8 of 10** |
| **Study 2 (8 trailers; 29 unique EEG participants)** |  |  |  |  |
| *Beetlejuice Beetlejuice* | 76 | 76 | 28 | Yes |
| *Lee* | 65 | 65 | 29 | Yes |
| *Joker: Folie à Deux* | 144 | 144 | 29 | Yes |
| *White Bird* | 135 | 135 | 29 | Yes |
| *Venom: The Last Dance* | 87 | 87 | 28 | Yes |
| *Gladiator II* | 73 | 73 | 10 | Yes |
| *Wicked* | 60 | 60 | 28 | Yes |
| *Kraven the Hunter* | 182 | 182 | 28 | Yes |
| **Movie trailer** | **Analyzed duration (s)** | **Complete 1-s windows** | **EEG participants (n)** | **Speech-feature timing** |
| **Study 2 subtotal** | **822** | **822** | **—** | **8 of 8** |
| **Total (18 trailers)** | **2,152** | **2,152** | **—** | **16 of 18** |

*Note.* Analyzed duration is the number of retained complete, nonoverlapping 1-s windows; source audiovisual files may contain an excluded fractional final second. EEG participant counts represent fixed complete-exposure samples for each trailer and must not be summed across rows. Study 1 included 40 unique participants and Study 2 included 29. Speech-feature timing indicates inclusion in the original 16-trailer subset; *A Quiet Place: Day One* and *Longlegs* contained no spoken words and were excluded from speech-derived analyses.

